# Hunting the One Piece: Homologue-Guided Construct Optimisation reveals new structural Insights about the FMN Riboswitch Aptamer

**DOI:** 10.64898/2026.12.18.775104

**Authors:** Jan-Åke Husmann, Ovidiu Todoran, Gaia Dolcetti, Abdelhamid Mohamed Aboulnaga, Kathrin Blatt, Vipul Panchal, Nathalie Reuter, Petri Kursula, Bengt Erik Haug, Ruth Brenk

**Affiliations:** Department of Biomedicine, University of Bergen, Jonas Lies vei 91, 5020 Bergen, Norway; Computational Biology Unit, University of Bergen, Thormøhlensgate 55, 5008 Bergen, Norway; BioPharmaceutical Chemistry, Discovery Sciences, Biopharmaceuticals R&D, AstraZeneca, Gothenburg 431 83, Sweden; Department of Chemistry and Centre for Pharmacy, University of Bergen, Allégaten 41, 5007 Bergen, Norway; Faculty of Biochemistry and Molecular Medicine, University of Oulu, Finland; LINXS Institute for Advanced Neutron and X-ray Science, Lund, Sweden

## Abstract

RNA is notoriously difficult to crystallise. Although multiple approaches were developed to improve the crystallisation outcome and X-ray resolution of RNA constructs, most rely on tedious, time-consuming trial and error strategies, including splitting the RNA into multiple strands. Here, we present a strategy to improve the X-ray resolution of an RNA element using the FMN riboswitch aptamer domain as an example, by bringing together gene family-wide thermodynamic stability predictions sampling all naturally occurring FMN riboswitch sequences and rational construct-optimisation steps. Both selected single-strand champion candidates stemming from two different organisms crystallised readily and diffracted to significantly higher resolution, revealing previously hidden structural details. Furthermore, we captured a previously unknown apo conformation of the riboswitch with an occluded binding pocket, providing for the first time structural evidence of how ligand binding to the FMN riboswitch influences gene regulation. Lastly, benchmarking RNA 3D structure prediction tools with the newly determined structures revealed a high level of memorisation resulting in physically impossible conformations highlighting the need for more structures of homologues to improve RNA structure prediction.

**Graphical abstract:** 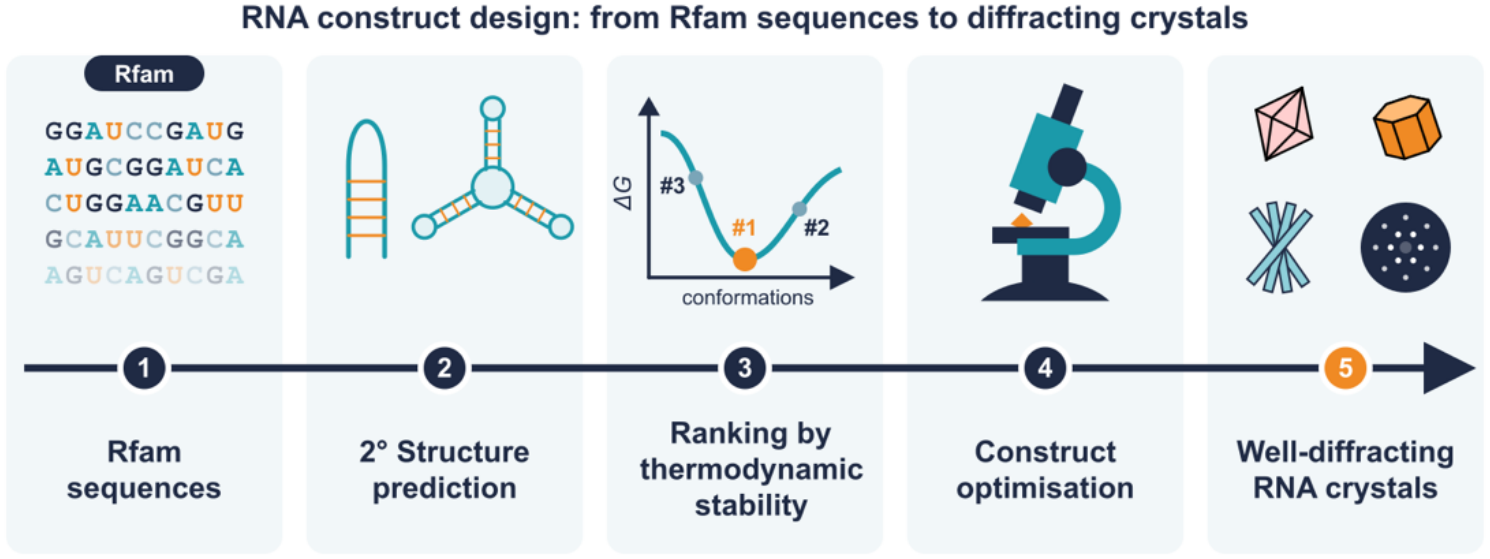

## Introduction

Structured RNAs are increasingly recognised as promising therapeutic targets,^1–3^ yet our structural understanding of these elements remains limited.^4^ In contrast to proteins, RNA structural biology is still in its infancy, largely because RNA is notoriously difficult to crystallise.^5^ While cryo-electron microscopy (cryo-EM) has emerged as an alternative method for structure determination, throughput is generally lower than for X-ray crystallography and many RNAs of interest are too small to be amenable to this method.^6^ Consequently, the number of experimentally determined RNA structures is small hindering the application of recent advances in protein structure prediction to RNA, where prediction accuracy remains well below that achieved for proteins.^7–9^ Overcoming this limitation will require the structural characterisation of a more diverse set of RNA families, as well as multiple homologues within these families. To achieve this, more knowledge driven construct design is needed to increase the chances of success. Here, we present a strategy to improve the X-ray resolution of an RNA element relying on natural sequence variation using the FMN riboswitch as an example.

Riboswitches are structured, metabolite-sensing RNA elements embedded in the 5′ untranslated regions of bacterial mRNAs that regulate downstream gene expression in cis upon specific ligand binding.^10,11^ They consist of an aptamer domain followed by an expression platform. Their absence in eukaryotes combined with essential roles in controlling biosynthesis of vitamins, amino acids, and cofactors in pathogenic bacteria makes them attractive targets for antibacterial agents with reduced off-target liabilities.^12^ Beyond their role as drug targets, riboswitches have become attractive tools in synthetic biology and biotechnology, where engineered variants serve as genetic switches and biosensors to control gene expression in response to specific small molecules.^13^ The flavin mononucleotide (FMN, Fig. 1d) riboswitch controls expression of genes required for riboflavin biosynthesis and transport in an off-manner, i.e. FMN binding shuts off gene expression. Similarly, binding of artificial ligands, such as ribocil, to the aptamer domain leads to depletion of riboflavin thereby impairing bacterial growth, making the FMN riboswitch a compelling antibacterial target.^14,15^

**Fig. 1.**
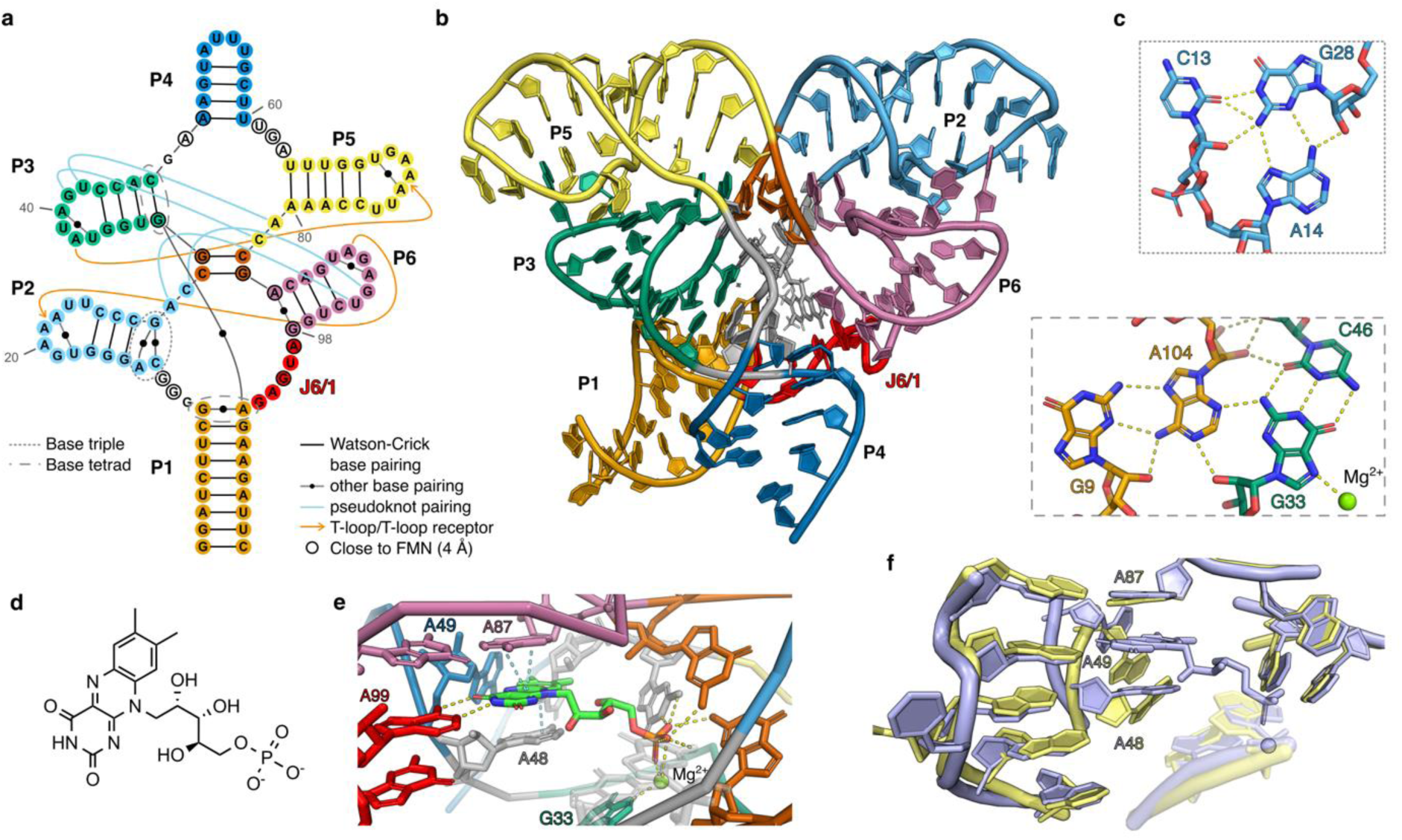
The structure of the *Fn* FMN riboswitch. **a**) 2D representation of the overall fold consisting of six stems (P1–P6), the functionally important J6/1 junction (red), two loop-helix pseudoknot pairings (cyan lines) around the central two-base pair (bp) helix (vermillion), and two T-loop/T-loop receptor interactions (orange lines). Grey lines indicate Watson-Crick base pairing and grey lines with a dot non-Watson-Crick base pairing. Residues in proximity (within 4 Å) to FMN are labelled with a black circle. The base multiplets shown in c are circled with dotted lines. **b**) 3D fold of the FMN riboswitch. **c**) Examples of base multiplets found in the aptamer domain. Left: The tetrad G9·A104·(G33–C46) connecting P1 with P3 and coordinating a magnesium ion in the phosphate binding pocket. Right: The triplet C13•G28•A14 closing the P2 stem. **d**) Chemical structure of the FMN ligand. **e**) FMN binding site. The isoalloxazine ring of FMN is sandwiched between A48 and A85 and forms Watson-Crick type hydrogen bonds with A99 while the phosphate group reaches deep into the pocket forming a salt bridge to a coordinated magnesium ion. Colour scheme: P1 (orange), P2 (sky blue), P3 (green), P4 (dark blue), P5 (yellow), P6 (purple), central two-bp helix (vermillion) and J6/1 region (red). **f**) Superposition of FMN-bound (blue) and apo (PDB ID 2YIF, yellow) structures of the FMN aptamer domain. All figures show the *Fn* FMN riboswitch structure with PDB ID 3F2Q except if stated otherwise. Alt text: Structural organisation of the *Fn* FMN riboswitch. The figure shows the secondary and three-dimensional architecture of the aptamer domain, highlighting six helical stems, a pseudoknot, tertiary interactions, and base multiplets. Further, the FMN ligand and its magnesium-mediated interactions in the binding pocket are also shown in addition to a comparison of ligand-bound and apo conformations demonstrating that the overall fold is largely pre-organised for FMN recognition.

The FMN riboswitch aptamer domain (in the following called FMN riboswitch) adopts a highly conserved and complex structure which has been structurally investigated using the *Fusobacterium nucleatum* (*Fn*) FMN riboswitch.^16^ The pseudo-symmetric butterfly-like architecture is built around a short central helix situated at the heart of the aptamer (Fig. 1a and b). Each 3′ end of the central helix is directly flanked by two pseudoknot-closing helix–loop Watson–Crick interactions formed between P2–L6 and P5–L3, while the 5′ ends are flanked by P3 and P6. The structure additionally contains four T-loop folds^17^ capping stems P2, P3, P5, and P6, which participate in two tertiary T-loop/T-loop receptors interactions between L5–L3 and L2–L6 (Fig. 1a).^18^ Furthermore, the fold contains several base multiplets stabilising the riboswitch fold. Of particular interest here are the tetrad G9•A104•(G33–C46) of which G33 is also part of FMN binding site and the triplet A14•C13–G28 which closes the P2 stem (Fig. 1c). Within the aptamer domain a pocket is formed in which the isoalloxazinyl moiety of FMN is sandwiched between the two adenine bases of A48 and A85 and forms Watson–Crick-like hydrogen-bond interactions with A99 (Fig. 1e). The phosphate group of FMN reaches deep into the pocket forming a salt-bridge with a magnesium ion. Due to this elaborate architecture, the aptamer core is highly conserved (Fig. S 1) tolerating only limited sequence variation.^19^

Most published FMN riboswitch crystal structures have only a resolution between 2.7–3.0 Å.^16,20,21^ This resolution range is insufficient to resolve ordered solvent molecules or define the binding pocket geometry at the precision required for structure-based drug discovery. Further, when attempting to improve the diffraction qualities of the *Fn* FMN riboswitch crystals, a split-RNA approach was used in which the riboswitch sequence was cut into two pieces that were annealed before crystallisation.^20^ This approach was mainly used in subsequent studies, but the crystallisation system comes with the downside of having to prepare two separate RNA strands.^14,15,20,22^ This makes structure determination with new ligands, for example stemming from recent fragment screens, tedious.^23^ The difficulties in obtaining well diffracting FMN riboswitch crystals are compounded by challenges inherent to the previously selected constructs. The *Fn* one-piece and two-piece constructs contain a thermodynamically unstable P4-stem, as demonstrated by recent simulations showing repeated opening and closing of the AU base pair at the bottom of the P4 stem.^24^ Furthermore, the P4-capping AUUU tetraloop is known to be unstable, potentially contributing to the crystallisation difficulties.^25^

The transition from the ligand-free to the ligand-bound state of the FMN riboswitch is still not fully understood. Specifically, FMN recognition by the aptamer domain raises questions on how FMN binding leads to altered gene expression. SAXS studies have shown that there is no significant change in the hydrodynamic radius between the ligand-bound and ligand-free FMN riboswitch.^26^ Further, structural probing studies of both the *Fn* and *B. subtilis* FMN riboswitch using SHAPE-MaP or nuclease digestion in the presence or absence of FMN have shown that the exposure of junction between P6 and P1 (J6/1, Fig. 1a) is ligand-dependent, even though only one residue of this motif, namely A99 directly participates in FMN binding (Fig. 1e).^16,20,27^ However, in all currently available apo structures (PDB IDs 2YIF, 6WJR, and 6WJS) no major differences between the FMN-bound and holo structure are evident with only A48 being slight rotated in one of the structures (Fig. 1f).^20,21^ While this is consistent with the SAXS data, none of these structures delivers a convincing explanation regarding the observed ligand-dependent flexibility of J6/1.

By using different optimisation approaches, structures of other RNAs have been determined with higher resolution than that of the FMN riboswitch structure. For example, using controlled dehydration of crystals, the structure of the glmS ribozyme was determined at 1.7 Å resolution.^28^ Likewise, the introduction of GU base pairs into stem regions outside of RNA binding pockets was shown to improve the X-ray resolution significantly, by improving local intra-helical stability by reducing molecular ‘frustration’ and local dynamics (e.g. for the 2′-dG-III-AU riboswitch from 3.0 Å to 2.2 Å).^29^ Furthermore, RNA stem length variation was crucial for the formation of productive crystal contacts in the HIV-1 matrix-tRNA complex.^30^ These results led us to believe that it should be possible to obtain structures of the FMN riboswitch with higher resolution with an optimised one-piece construct potentially revealing more details on ligand recognition.

Here, we describe a homologue-guided construct optimisation strategy based on natural sequence variation, utilising all available FMN riboswitch sequences in Rfam in combination with secondary structure prediction to design an FMN riboswitch construct with improved crystallisation properties.^31^ With this strategy, we obtained two one-piece constructs allowing us to determine FMN-bound crystal structures at around 2.4 Å resolution. These structures reveal for the first time a well-ordered solvent network within the binding pocket, providing a rigorous structural foundation for future structure-based drug design campaigns. In addition, we obtained a novel apo structure with a closed binding site with < 2.4 Å resolution that together with molecular dynamics (MD) simulations provides new structural insights into the binding mechanism of the FMN riboswitch consistent with previous SAXS and structural probing data.^16,20,26,27^ Furthermore, the obtained new structures were used to benchmark both 2D and 3D structure prediction tools revealing issues with training basis and highlighting the need for homolog structures to advance RNA structure prediction.

## Materials and Methods

### Secondary structure prediction

All sequences in the FMN riboswitch family (Rfam ID RF0050) available in Rfam in January 2023 (in total 4238) were retrieved and analysed using the Vienna RNA package 2.0 (RNAfold).^31,32^ The thermodynamic descriptors minimum free energy (MFE), MFE frequency, and ensemble diversity were computed for each sequence using RNAFold. Sequences were ranked by ensemble diversity and then filtered for MFE frequency > 0.50. Predicted MFE secondary structures of these candidates were visually compared to the canonical *Fn* FMN riboswitch fold to verify structural consistency with the reference crystal structure (PDB ID 3F2Q).

### DNA templates

DNA templates and primers were obtained from GenScript (Table S 2). The bottom-strand single-stranded DNA (ssDNA) OS01 template was combined with an equimolar concentration of the T7 RNA polymerase promoter sequence and annealed by heat denaturation at 95 °C for two minutes followed by 30 min cooling on ice and was used without further purification in the subsequent *in vitro* transcription (IVT) reaction. The plasmid templates (OS02, PC01 and PC02) were linearised and amplified by PCR using Phusion™ High-Fidelity DNA Polymerases (Thermo Scientific™) under the following cycling conditions: initial denaturation at 98 °C for 30 s, followed by 35 cycles of 98 °C for 8 s, 55 °C for 15 s, and 72 °C for 30 s, with a final extension at 72 °C for 5 min. DNA was purified by chloroform-phenol extraction and used in the subsequent IVT reaction. Top-strand single-stranded DNA (ssDNA) OS03 template was combined with an equimolar concentration of the bottom-strand promotor. The ssDNA template was converted into a dsDNA template by a single-step PCR using Phusion™ High-Fidelity DNA Polymerases (Thermo Scientific™) consisting of heat denaturation at 95 °C (2 min), annealing at 65 °C (2 min) followed by elongation at 72 °C (60 min). DNA was purified by chloroform-phenol extraction and used in the subsequent IVT reaction.

### IVT and RNA purification

FMN riboswitch RNA was synthesised via IVT using T7-RNA polymerase (T7RNAP).^33^ The 5 mL reaction conditions were 60 mM HEPES (pH 8.0), 10 mM NTP-mix (pH 8.0), 75 mM Mg(OAc)_2_, 40 mM DTT, 2.25 mM spermidine, 100 nM linear DNA template (Table S 2), 10 % DMSO and 0.2 mg/mL T7RNAP. The IVT reaction was incubated between 4–5 h at 37 °C. Afterwards, the precipitated magnesium pyrophosphate was solubilised using 1 mL of 0.5 M EDTA (pH 8.0). RNA was concentrated and washed with nuclease-free water (NFW) using 3 kDa MWCO Amicon Ultra-15 Centrifugal Filter tubes (Sigma-Aldrich). RNA was supplemented with 2 mL RNA loading dye (NEB) and purified via denaturing PAGE gel electrophoresis. RNA of interest was visualised with UV-shadowing, marked, and extracted via the crush-and-soak method using extraction buffer (0.3 M NaOAc, 2 mM EDTA, pH 5.2) on a shaking plate at 4 °C overnight. Gel-pieces were pelleted by centrifugation for 5 min at 4 °C and 4000 g. The supernatant was removed, filtered through 0.2 µM filters, and the RNA was precipitated by adding 3 volumes of ethanol and incubation over night at –20 °C. RNA was pelleted through centrifugation for 1 h at 4 °C and 4000 g. The supernatant was discarded, and the pellet was solubilised in 250 µL NFW.

PC02 RNA was further subjected to additional purification by anion-exchange chromatography on an ÄKTA pure™ system (Cytiva) equipped with a HiRes Capto Q column (Cytiva).^34^ The chromatography system was first flushed and treated with 0.5 M NaOH for 15 min, then thoroughly rinsed with NFW before sample application. A linear salt gradient was applied to elute the RNA, starting from binding buffer (20 mM HEPES, 100 mM KCl, 2.5 mM MgCl₂, pH 7.5) and transitioning to elution buffer (20 mM HEPES, 1 M KCl, 2.5 mM MgCl₂, pH 7.5). Eluted fractions were assessed by denaturing PAGE (10% polyacrylamide, urea), and selected fractions were combined. The pooled RNA was precipitated using sodium acetate and ethanol, then buffer-exchanged using Zeba™ Spin Desalting Columns (Thermo Scientific™).

The concentration was determined using a NanoDrop (Thermo Scientific™) measured at λ = 260 nm.

### Crystallisation and structure determination

RNA was buffer-exchanged into refolding buffer (Table S 3) and subjected to a thermal refolding protocol: incubation at 95 °C for 2 min followed by cooling on ice for 30 min. RNA concentration was adjusted to 100–250 µM. For ligand-bound structures, FMN was added to achieve a final concentration of 0.75–1.0 mM (Table S 3).

Crystallisation trials employed sitting drop vapor diffusion at 20 °C, with RNA and reservoir solution mixed in 1:1, 1:2, and 2:1 ratios to give final drop volumes of 300 nL. Crystals were obtained from commercial screens including HELIX™ HT-96 (Molecular Dimensions), Natrix HT (Hampton Research), and Ligand-Friendly Screen HT-96 (Molecular Dimensions). Crystals were mounted in LithoLoops (Molecular Dimensions) and flash-cooled in liquid nitrogen after cryoprotection (Table S 3). Diffraction data were acquired at beamlines P11 (DESY, Hamburg),^35^ bioMAX (MAX IV, Lund),^36^ and MASSIF-1 (ID30A-1) (ESRF, Grenoble),^37,38^ with image processing performed using facility-provided automated pipelines except for the data set for the PC02-apo structure which was processed manually with XDS.^39^ For the dataset for the apo structure STARANISO was used for anisotropicity corrections.^40^ Initial phases were obtained via molecular replacement in PHASER^41^ using PDB ID 3F2Q or an AlphaFold 3 (AF3)^42^ model (only for PC02-apo) as a search model. Models were refined through iterative cycles of manual building in Coot^43^ and refinement using phenix.refine.^44^ Model quality was assessed using Coot validation tools. Anomalous difference Fourier and maps were generated within the PHENIX suite. The beamline was not tuned to the K-edge of cobalt, but the anomalous scattering of cobalt was sufficient at the wavelength of the beamline to obtain sufficient anomalous signal to determine the position of cobalt ions. Crystallographic statistics are provided (Table S 4) and coordinates with structure factors have been deposited in the PDB^45^ (accession codes in Table S 4).

### Pocket volume calculation

Binding pocket volumes were calculated using a custom Python script employing a grid-based approach. All structures were superimposed in PyMOL (Schrödinger, LLC) and a cubic box with edge length 12 Å was centred around the FMN binding site. A 3D grid was generated at 0.5 Å spacing throughout the box. Grid points overlapping with any RNA heavy atom (based on standard van der Waals radii with an added solvent probe radius of 1.4 Å) were excluded. The remaining unoccupied grid points were summed and multiplied by the grid spacing to yield the pocket volume in cubic Ångström (Å^3^). Waters, ions, and ligand atoms were excluded prior to volume calculation. The binding pocket box was visualised as a CGO wireframe object in PyMOL (Schrödinger, LLC).

### RMSD calculations

Pairwise structural alignment was performed using US-align with default parameters.^46^ The two PDB-format structures were superimposed by maximising the TM-score, and the RMSD was calculated over the aligned residues after superposition and reported in Ångström (Å).

### Molecular Dynamics simulations

To investigate the stability of the PC02 structures, MD simulations were run on three systems with three repeats each. The apo structure (PC02 apo) was used to simulate the ligand-free state. Crystallographic water molecules and ions were removed, with exception of the phosphate in the binding pocket. The holo structure (PC02 bound to FMN) was used to simulate the ligand-bound state. FMN was kept in the binding site in addition to five crystallographic water molecules and a Co^2+^ ion, which was modelled as Mg^2+^, due to their similar ionic radii. Finally, the holo structure was also used after manually removing FMN, ions, and waters to simulate a ligand-free holo conformation.

The CHARMM-GUI was used to prepare each system for the simulations using its “solution builder” module.^47^ Each system was solvated with TIP3P waters and neutralised with 0.10 M MgCl_2_ in an octahedral box. The RNA was parametrised using the OL3 Amber force field, while the GAFF2 force field was used for the ligand, and the 12-6-4 model for ions.^48–50^

Each system was subjected to an extensive equilibration protocol consisting of three parts. In the first part, the systems underwent a 10,000-step energy minimisation followed by stepwise heating at 10, 100, 200, and 300 K for 0.1 ns at each temperature with an integration step of 1 fs. The second part consisted of an NVT equilibration of 12.5 ns with an integration step of 2 fs, where constraints were gradually scaled down from 1.0 to 0.5, 0.25, 0.1 and finally 0 in intervals of 2.5 ns, using the Langevin thermostat to control the temperature. The final part of the equilibration consisted of an NPT equilibration for 5 ns with a 2 fs integration step and no constraints, using the Nose-Hoover Langevin Piston to control the pressure.

After equilibrating the systems, the production runs were done in an NPT ensemble with an integration step of 2 fs for 200 ns in triplicate. The simulations of the apo system were later extended to 500 ns, and simulations of the FMN-free holo system were extended to 1 µs.

All simulations including the equilibration and production protocols were run on the LUMI supercomputer using the NAMD3.0.2 software.^51^ MD simulations were visualised and analyzed using VMD 2.0.0a6.^52^ Root mean squared deviations (RMSDs) were calculated on the RNA backbone, ignoring hydrogen atoms, after aligning all the frames from the simulations to the RNA backbone of the original PC02 crystal structures. Root mean squared fluctuations (RMSFs) were calculated on the C4’ backbone atom of each RNA residue after aligning the RNA backbone to itself in the first frame of the simulation.

### Secondary structure prediction using different tools

Different tools were evaluated for the performance to predict the secondary structures of the here determined FMN riboswitch structures. Given the presence of pseudoknot motifs in the FMN riboswitch, tool selection was restricted to methods that support pseudoknot prediction and was guided by the pseudoknot performance assessment in the broader benchmarking study of Zhang et al.^53^ E2EFold^54^ and REDfold^55^ were excluded based on their poor benchmarked performance, while SPOT-RNA2^56,57^ was omitted because of its substantial data requirements. Thus, RNAfold v2.6.4 was evaluated alongside the pseudoknot-capable algorithmic methods RNAstructure–ProbKnot v6.5,^58,59^ iPKnot v1.1.0,^60^ and SQUARNA v2.3,^61^ as well as the machine-learning-based methods UFold v1.2 (with (UFold_nc) and without (UFold) noncanonical interaction prediction enabled),^62^ KnotFold,^63^ and the hybrid thermodynamic–deep-learning method MXfold2 v0.1.2.^64,65^ As MXFold2 alone does not support pseudoknot prediction, its predicted secondary structures were further processed using CParty v3.8.2,^66^ and the maximum expected accuracy (MEA) structure among the resulting predictions was used for the comparison. To ensure consistency across all methods, predictions generated in alternative formats were converted to dot-bracket notation prior to analysis.

Leontis/Westhof base-pairing annotations were extracted from the obtained PDB structures using FR3D^67^ and converted to dot-bracket notation, serving as the reference for comparison with predicted secondary structures.

Prediction performance was evaluated at the base-pair level using the F1-score, as proposed by Mathews and applied in the benchmarking study of Zhang et al. (Eq. 1-3).^53,68^

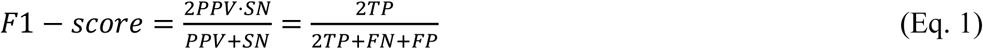

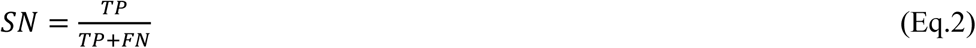

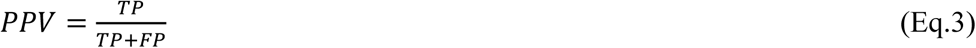

Base pairs involving residues that are unmodeled in the reference 3D structures were discarded from the analysis. To evaluate pseudoknot performance, we quantified the fraction of correctly recovered pseudoknot base pairs among the four total interactions constituting the two conserved P2–L6 and P5–L3 pseudoknots in FMN riboswitches, requiring both correct base pairing and correct classification as pseudoknot interactions.

Furthermore, folding stability of each predicted secondary structure was estimated using efn2 from the RNAstructure package.^59,69,70^ Predicted structures were supplied in dot-bracket format and evaluated using default RNA thermodynamic parameters. Because efn2 does not support noncanonical base-pair interactions, any predicted pairs other than canonical Watson–Crick (A–U, G–C) or wobble (G–U) pairs were converted to unpaired positions prior to free-energy calculation. Since raw minimum free energy (MFE) values are strongly correlated with sequence length, we calculated the adjusted MFE (AMFE) for each sequence (Eq. 4) which is obtained dividing the MFE by the length and multiplying by 100 and represents the free energy per 100 nucleotides.^71^

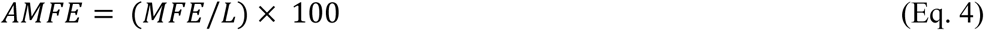

### 3D structure prediction

Structural models of the FMN riboswitch constructs OS03 and PC02 were generated using AF3 (v3.0.2), Boltz-2 and ESMFold-2.^42,72,73^ For each construct, predictions were performed in both the ligand-free (apo) and FMN-bound (holo) states, yielding a total of four independent models. In the holo predictions, the riboswitch sequence was co-folded with FMN to allow explicit modelling of RNA-ligand interactions, whereas apo predictions were generated using the RNA sequence alone. AF3 was executed using its default model settings, with the complete database-assisted pipeline enabled for automated multiple sequence alignment (MSA) generation and template retrieval. Boltz-2 and EMSFold-2 predictions were conducted on the tamarind.bio webserver with standard settings.

## Results

### Thermodynamic profiling of natural FMN riboswitch sequence space

We used a homologue-guided optimisation strategy to identify an FMN riboswitch construct with improved crystallisation properties. For that purpose, we exploited the natural sequence variation sampled by evolution across all known FMN riboswitch homologues to identify sequences predicted to have a stable fold (Fig. 1a). All 4238 FMN riboswitch sequences available at that time were retrieved from the Rfam database and subjected to secondary structure prediction using the Vienna RNA package.^31,32^ For each sequence, three thermodynamic descriptors to characterise the thermodynamic stability and structural homogeneity were calculated using RNAfold: the minimum free energy (MFE), the MFE frequency, and the ensemble diversity. The MFE reflects the stability of the lowest-energy predicted secondary structure, the MFE frequency quantifies how strongly this structure dominates the Boltzmann ensemble, and ensemble diversity describes the average structural heterogeneity across sampled conformations. We assumed that the ensemble diversity most directly reflects the degree of conformational heterogeneity, which is known to influence productive crystal lattice formation.^5^ Further, MFE scales with sequence length, inherently favouring longer constructs with more opportunities for base-pair stacking albeit with an expected lower chance to form well diffracting crystals.^74^ Therefore, the sequences were primarily ranked by ensemble diversity, with low-diversity candidates subsequently being filtered for high MFE frequency to identify those combining predicted structural homogeneity with predicted thermodynamic stability. Among the top sequences with an ensemble diversity < 4.50 (corresponding to 22 sequences), four candidates had a MFE frequency > 0.50 (Table S 1) compared to an ensemble diversity of 14.6 and a MFE frequency of 0.19 of the *Fn* FMN riboswitch (Fig. 2b).

**Fig. 2.**
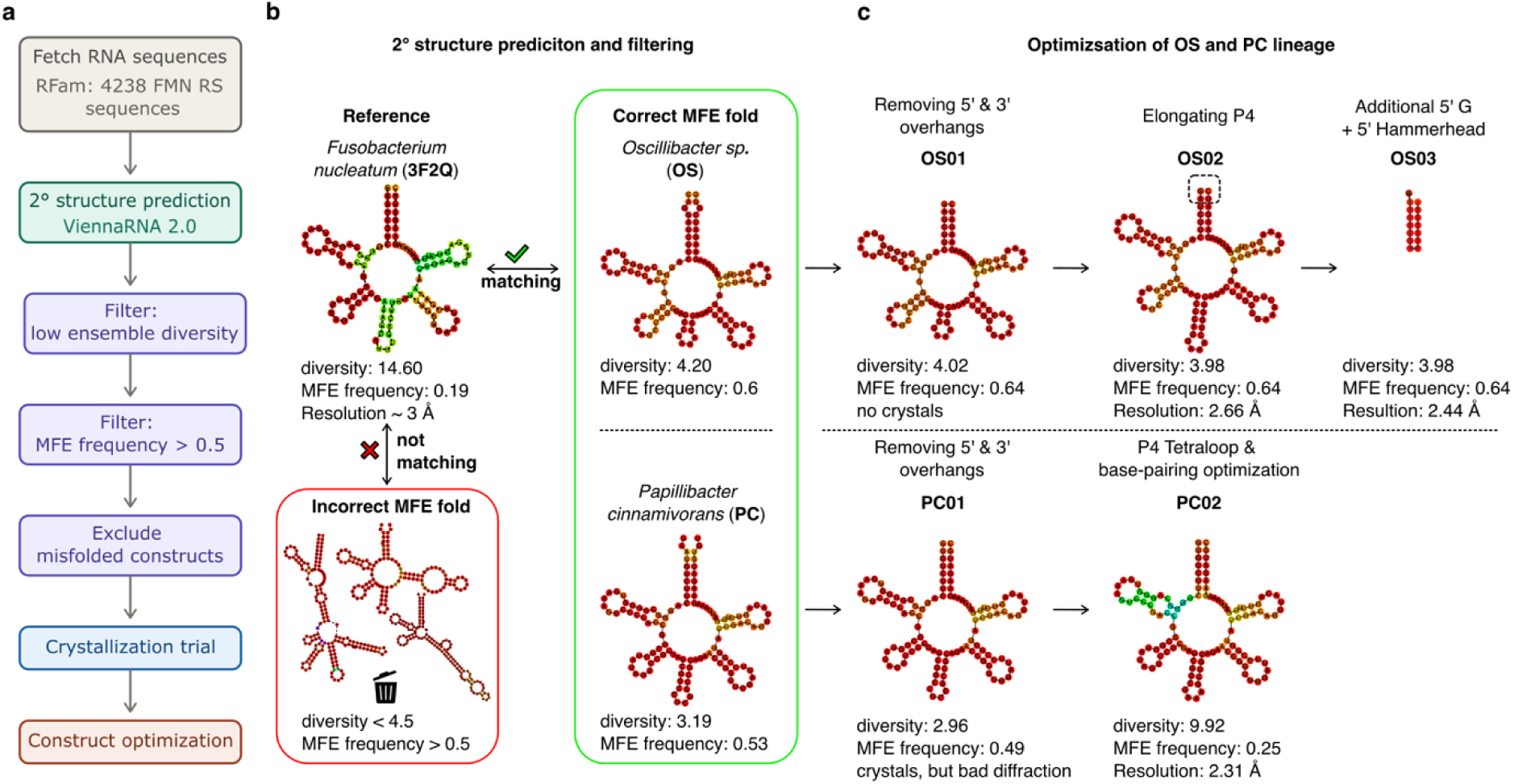
Construct optimisation strategy. **a**) Schematic workflow. **b**) After filtering sequences based on low ensemble diversity and high MFE frequency, the predicted 2D fold was compared to reference (*Fn* FMN riboswitch, PDB ID 3F2Q) and folds not matching were discarded leaving only two constructs stemming from *Oscillibacter sp.* (*OS*) and *Papillibacter cinnamivorans* (*PC*). **c**) Optimisation of the OS and PC lineages: trimming overhanging nucleotides at 3′ and 5′; varying P4 stem length and tetraloop motifs. Alt text: Diagram showing a computational and experimental construct-design pipeline. Based on secondary-structure prediction and thermodynamic descriptors less promising candidates were removed, leaving two sequence lineages that were further optimised, leading to constructs suitable for high-resolution structure determination.

As further selection criterion, the predicted MFE secondary structure of each candidate sequence was compared to the canonical *Fn* FMN riboswitch fold in 2D (Fig. 1b). To validate this approach the predicted 2D-MFE structure of the *Fn* FMN riboswitch was compared to the experimentally determined 2D structure. This showed that there was generally a good agreement for the stems P1–5 while the prediction for P6 was off and the prediction for the central two bp helix was absent (Fig. S 2). The reason for the discrepancy is that RNAfold cannot predict non-Watson–Crick base pairs as well as long range base pairings such as the central two bp helix and its flanking pseudoknot interactions, resulting in the prioritisation of alternative conformations.^53^ Thus, the sequences were compared only against the predicted canonical structure and those whose predicted MFE structure (Table S 1) failed to substantially match this were excluded on the basis that their thermodynamic descriptors (ensemble diversity, MFE frequency, and MFE) characterise an irrelevant conformational space and were therefore uninformative for crystallisation construct selection. Only two out of the remaining four top sequence candidates resembled the predicted 2D-MFE fold of the *Fn* FMN riboswitch, namely the sequences from *Oscillibacter sp*. (OS) and *Papillibacter cinnamivorans* (PC) (Table S 1). Consequently, these sequences were selected for further studies. For each parental sequence, overhanging nucleotides at the P1 stem termini were removed to reduce conformational disorder at the construct ends and minimise sample heterogeneity. This yielded the initial constructs OS01 and PC01 (Fig. 1c) which formed the foundation of two independent optimisation lineages. These constructs have a sequence identity of 78% and 69%, respectively, compared the *Fn* sequence used previously for crystallisation and a 76% pairwise sequence identity (Fig. S 4).

### Iterative optimisation of the OS lineage

Construct OS01 is in total 4 nucleotides (nts) shorter than the *Fn* sequence previously used for crystallisation (Fig. S 3). It is predicted to have a higher thermodynamic stability (Fig. 2c, Table S 1) which can be attributed to an overall increased GC content (GC(OS01) = 56.5 % vs. GC(*Fn* construct) = 46.4%, Table S 1) as well as the naturally occurring thermodynamically stable GAAA tetraloop capping the P4 stem while the *Fn* construct harbours the less stable AUUU loop in this position.^25^ In addition, the P4 stem is shortened. However, initial crystallisation screenings did not yield any crystals using OS01.

To improve the crystallization properties of OS01 we focused on the P4 stem. Given that stem length is a key determinant of crystal contact geometry, we hypothesised that extending the P4 stem could improve the probability of productive lattice contacts.^30^ Further, covariance studies of the FMN riboswitch revealed that the P4 stem is the least conserved structural element within the aptamer domain displaying considerable variation in both sequence and length (Fig. S 1).^19^ Accordingly, three additional base pairs were introduced into the P4 stem of OS01, producing the construct OS02 (Fig. 2b, Table S 3). Co-crystallisation of OS02 with FMN yielded well-formed crystals that diffracted X-rays to 2.66 Å resolution (Table S 4).

Examination of the difference electron density maps of OS02-FMN revealed a region of unmodelled density at the 5′ terminus of the P1 stem (Fig. S 5). This density is consistent with the presence of a non-templated nucleotide appended to the 5′ end of a fraction of transcripts by T7 RNA polymerase, which is a well-known source of terminal heterogeneity in IVT preparations.^75^ To obtain more homogeneous RNA, the construct was redesigned to incorporate an additional 5′ guanosine in combination with a 5′ hammerhead (HH) ribozyme that self-cleaves co-transcriptionally, producing defined 5′ ends.^76^ Together, these modifications yielded the construct OS03 (Fig. 2c, Table S 2, Table S 3). Co-crystals of OS03 with FMN diffracted to 2.44 Å resolution, improving upon OS02 and allowing us to model the highest-resolution FMN riboswitch structure compared to those reported at that stage of the project (Table S 4). Furthermore, the addition of the 5′ HH ribozyme allowed us to also incorporate an previously optimised promotor sequence (Table S 2), to improve IVT yields 2 to 3-fold (up to 3 mg/mL of isolated RNA per mL IVT reaction volume; data not shown).^77^

### Iterative optimisation of the PC lineage

The PC01 construct was predicted to have a lower thermodynamic stability than OS01 (Fig. 2b, Table S 1), even though it has a slightly higher GC content (GC(PC01) = 60.9%, Table S 1). The construct is 7 nts longer than OS01 and 3 nts longer than the *Fn* construct. Compared to the latter, the P4-stem is extended by 1 base pair, and an additional U is inserted into the loop region of P5 (Fig. S 3). Furthermore, PC01 contains the rare but thermodynamically stable CUCG tetraloop capping the P4 stem.^78,79^

To produce the PC01 RNA, we had learned from the optimisation of the OS lineage and immediately incorporated the 5′ HH ribozyme with the optimised promotor sequence, ensuring high yielding IVT reactions with homogeneous 5′ ends simultaneously. The obtained PC01 RNA readily formed co-crystals in the presence of FMN. However, they diffracted poorly and were not amenable to structure determination. To improve the crystallisation properties, we decided to incorporate the well-studied GAAA tetraloop instead of the CUCG tetraloop capping the P4 stem. The GAAA tetraloop combines high thermodynamic stability with a compact and crystallographically tractable base-stacking geometry known to engage in RNA–RNA interactions.^80,81^ Furthermore, we tried to recreate two base multiplets found in the *Fn* structure, namely the G9•A104•(G33–C46) tetrad and the C13•G28•A14 triple (Fig. 1e) which we believed would stabilize the P1 and P2 stems by allowing the formation of additional hydrogen bonds. These multiplets cannot be formed with the parental PC01 sequence based on the 2D structure prediction. For that purpose, the point mutations G14A and C28G were introduced to restore the base triple and the A9G substitution to fully recapitulate the hydrogen-bond network of the base tetrad (Fig. S 6). Two naturally occurring G•U wobble pairs in the P1 stem were deliberately retained. While these introduce mild local structural perturbation, they were judged likely to provide the degree of backbone flexibility required for the formation of productive crystal packing contacts.^29^ By analogy, a G•U mismatch was deliberately introduced into the P4 stem to potentially fulfil a similar role in this element (Fig. S 6). Notably, through introducing these point mutations the MFE frequency dropped below our initial thresholds for MFE frequency, by going from PC01 to PC02 (Fig. 2c). Nonetheless, the resulting construct, PC02, was successfully co-crystallised with FMN and the crystals diffracted to 2.49 Å resolution (Table S 4).

### Comparative assessment of FMN riboswitch crystal structures

The sequences in all three co-crystals with FMN adopt the same overall fold, and this fold is very similar to the *Fn* structure (Fig. 3a). The complex PC02-FMN has a slightly higher backbone RMSD compared to the *Fn* structure than found for the OS/*Fn* pairs (OS02 vs. *Fn* structure: RMSD = 1.45 Å over 107 residues, TM-score 0.92; OS03 vs. *Fn* structure: RMSD = 1.35 Å over 107 residues, TM-score 0.92; PC02 vs. *Fn* structure: 2.51 Å over 107 residues, TM-score 0.79). The largest structural variability is found in the P4 stem which is also the least conserved part among FMN riboswitch sequences (Fig. S 1). In the *Fn* structure in complex with FMN (PDB ID 3F2Q), large parts of the P4 stem were not resolved (Fig. 3a). In the here determined FMN complexes this part is well resolved adopting a similar conformation in the OS02 and OS03 structures while being twisted relative to these two structures in the PC02 structure. In all three structures, the FMN binding pocket is highly conserved and identical to the *Fn* pocket, both in sequence and structural arrangement (Fig. 3b).

**Fig. 3.**
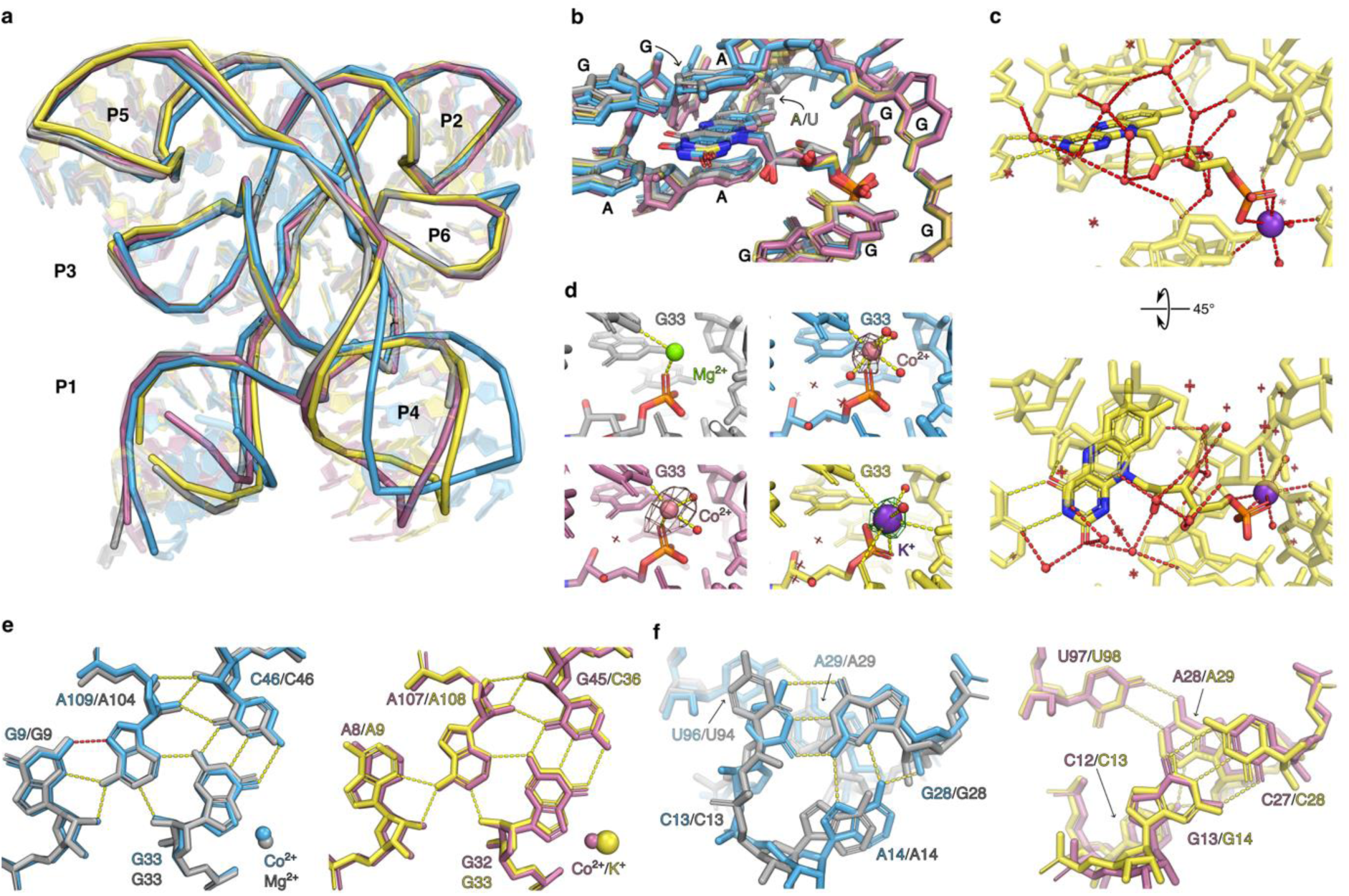
Comparative assessment of FMN riboswitch-ligand complexes. Colour code in all panels: reference structure of the *Fn* one-piece construct (PDB ID 3F2Q) in grey, PC02 structure in blue, OS02 structure in magenta, and OS03 structure in yellow. **a**) Superposition of the FMN riboswitch constructs OS01, OS03, and PC02 with the *Fn* reference structure. **b**) View into the binding site of the superimposed structures. **c**) Water network (red speres) around FMN in the OS03 binding site with putative hydrogen bonds shown as dashed red lines. **d**) Identity of the metal ion coordinating the FMN phosphate group: Mg²⁺ (green) in the *Fn* reference structure, Co²⁺ in the PC02 and OS02 structures (pink mesh: anomalous Fo–Fc map, contoured at 5σ), and K⁺ in the OS03 structure (green mesh: K⁺ Fo–Fc omit map, peak height of >9σ, contoured at 6σ). **e**) The base tetrad in the *Fn* and the PC02 structure (left) contains the same bases, while in OS02 and OS03 (right) G9 is replaced by an A. Consequently, in the first group of structures an additional hydrogen bond is formed (red dashed line). **f**) The P2 stem is closed by the C13•G28•A14 base triple in the *Fn* and PC02 structures, whereas in the OS02 and OS03 structures it is closed by a canonical Watson-Crick base pair between the bases G13/14 and C27/28. The displaced C12/C13 instead engages with the A28/29–U97/98 pseudoknot, forming an alternative base triple. Alt text: Superposition of four FMN riboswitch structures demonstrating near-identical overall architectures and FMN binding site geometries. Detailed views highlight differences in coordinated metal ions, a previously hidden hydration network, and differences in a base tetrad and base triple.

Judging by crystallographic parameters, the quality of the OS03 structure is higher than that of the PC02 structure, despite similar resolution (2.44 Å vs. 2.49 Å, Table S 4). The overall crystallographic quality of PC02 is compromised by elevated atomic displacement parameters (B-factors, Fig. S 7d) throughout the model, indicating greater residual disorder (Table S 4). The OS03 structure has lower B-factors (Fig. S 7c) and, critically, reveals for the first time a well-ordered network of water molecules (Fig. 3c). This solvent network connects the D-ribityl moiety of FMN to the surrounding binding pocket residues via hydrogen bonds.

Further, a difference in cation coordination to the ligand FMN was found in the binding sites of different FMN riboswitch structures. In the original *Fn* FMN riboswitch structure (PDB ID 3F2Q) a central Mg^2+^ ion was placed adjacent to the phosphate moiety of the FMN ligand (Fig. 3d). In contrast, in both the PC02 and OS02 structures, anomalous difference Fourier maps (countered at >5σ) allowed us to identify the position of cobalt ions throughout the structures (Fig. S 8) and also indicated the presence of a cobalt ion in the central position adjacent to the phosphate group of FMN (Fig. 3d). While Co^2+^ was present in the mother liquor of PC02 crystals, for crystallising OS02 cobalt was only present as Co^3+^ (as [Co(NH_3_)_6_]^3+^). However, cobalt hexamine is susceptible to photoreduction and the reduced Co^2+^ amine complex is labile, which is the probable source of the observed Co^2+^ ion in the binding site.^82^ More interestingly, the electron density found in this central position of OS03 indicated that the ion was not at the same place as in the other structure but slightly shifted. Further, the heptameric coordination sphere and bond distances were in accordance with a monovalent potassium ion (Fig. 3d). Previously, only divalent ions were found to occupy this position.

The *Fn* riboswitch structure contains a base tetrad (Fig. 1e). The introduced A9G mutation in PC02 (Fig. S 6) successfully recapitulated the tetrad found in the *Fn* structure (Fig. 3e). The tetrad is also naturally present in OS02 and OS03, but because these constructs contain a G in this position one fewer hydrogen bond is formed.

The P2 stem is closed by a base triple in the *Fn* FMN riboswitch structures (Fig. 1e). The mutations G14A and C28G introduced in PC02 successfully recapitulated the base triple resulting in the base triple architecture A14•C13–G28 (Fig. 3f). However, in the PC02 structure a Watson-Crick base pair is formed between C13 and G28 whereas in the *Fn* structures A14 and C28 form a non-Watson Crick interaction (Fig. 1e vs. Fig. 3f). The sequences of the *Oscillibacter sp.* lineage were not altered in this region. Instead, in the structures of OS02 and OS03 residue 13/14 (OS02/OS03 numbering) remained a guanosine engaging in a canonical Watson-Crick base pair with C27/28. The displaced C12/C13 instead engages via a Hoogsteen-edge interaction of with the A28/29•U97/98 pseudoknot, forming an alternative base triple.

Finally, the tetraloop at the end of the P4 stem was modified to GAAA in the PC02 construct as that loop had been described to facilitate crystal contacts.^83^ However, in the determined structure no such contact is formed by this loop. Instead, the P4 stem itself is engaged with multiple other symmetry mates (not shown).

### The PC02 apo structure has an occluded FMN binding pocket

Crystallisation trials with construct PC02 yielded also an apo structure with 2.34 Å resolution in a hexagonal space group with an elongated z-axis (Fig. 4a, Table S 4). The asymmetric unit contains two FMN riboswitch monomers (Fig. 4b) that are largely similar (backbone RMSD = 1.36 Å over 115 residues, TM-score 0.93, Fig. 4d) and that overall adopt the same fold as the ligand bound structure. The two monomers diverge mainly in the conformation of the P5 stem. This difference might be caused by a crystal contact between the P5 stems of monomer A and B from a symmetry-related asymmetric unit (Fig. 4c,d). This stem-loop-mediated contact between both monomers could not be modelled unambiguously in either copy. This region displays elevated B-factors (Fig. S 7e,f) and attempts to build a clash-free conformation resulted in unaccounted difference density (Fo–Fc), persisting through extensive iterative rebuilding. We interpret this as evidence of local structural heterogeneity at this interface. In our final model, the conformation of the P5 stem in monomer A closely resembles that of the FMN-bound structure, with U72 rotated inward and A38 sandwiched between G74 and A75 forming T-loop/T-loop receptor interactions (Fig. 4c). However, due to clashes with the neighbouring asymmetric unit this conformation could not be modelled in monomer B. Instead, we modelled this area in a different conformation: direct π–π stacking between G74 and A75 displaces A38 and U72, which are rotated outward relative to their positions in monomer A (Fig. 4c). Furthermore, in both monomers a phosphate stemming from the crystallisation buffer is present in the phosphate binding pocket (Table S 3).

**Fig. 4.**
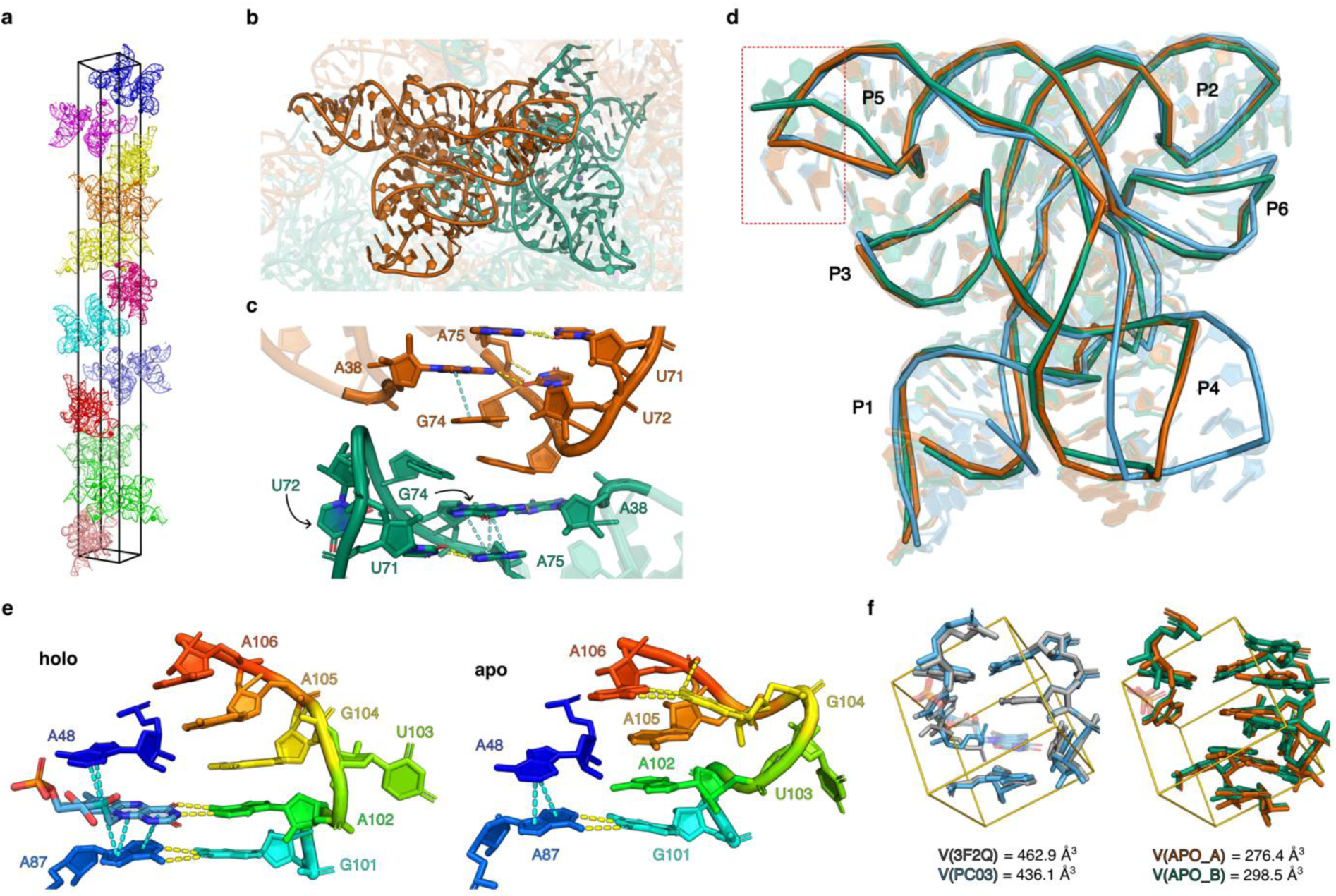
Apo structure of PC02. **a**) Unit cell of the PC02 apo structure. **b**) The asymmetric unit consists of two monomers, monomer A (vermillion) and B (green). **c**) Interaction of the P5 stems of monomer A and B (red box in d). P5 of monomer B (green) displays a different base stacking compared to monomer A (vermillion) with which it forms crystal contacts via their P5 stems. **d**) Superposition of apo monomers A and B with the FMN-bound PC02 structure (sky-blue). **e**) J6/1 junction region A102–A106 together with neighbouring residues A48 and the two P6-closing bases A87 and G101 in the holo (FMN-bound) PC02 structure (left) and the apo structure (right). A48 and A87 form π–π-stacking interactions and residue G104 is extruded in the apo structure, resulting in a closed binding site. **f**) Volume of the FMN binding pocket in the *Fn* structure (PDB ID 3F2Q), PC02 (left) and both apo monomers A and B (right). Alt text: Structural analysis of the apo PC02 FMN riboswitch crystal revealing two monomers occupying the asymmetric unit. These monomers differ only between their P5 stems to form a crystal contact. Comparing the obtained apo structure to the FMN-bound structure reveals extrusion of G104 and π-stacking between A48 and A87 resulting in a remodel J6/1 region with a closed ligand-binding site and a reduced binding pocket volume.

Compared to the FMN-bound structure, we observed in the apo structure in both monomers structural changes in the FMN binding pocket close to where the isoalloxazinyl moiety would bind (Fig. 4e). This stands in contrast to previously published apo structures, in which the binding site closely resembles the holo structure (Fig. 1f).^20,21^ While in the ligand bound structures FMN is sandwiched between A48 and A87 (corresponding to A85 in the *Fn* construct) in the apo structure determined here these residues interact directly with each other via π–π stacking interactions (Fig. 4e). The stacking of these adenine bases is further accompanied by a local reorganisation of the J6/1 junction stretching from A102 to A106. In the FMN-bound structure, A102 (A99 in the *Fn* construct) is directly engaged in ligand recognition forming two hydrogen bonds with the isoalloxazinyl moiety (Fig. 4e, Supp. Movie). In addition, in the ligand-bound structure, the purine residues in this junction form an extensive π–π stacking network extending from P6 along the entire J6/1 junction in which G101–A102–G104–A105–A106 are stabled on top of each other while U103 is outward oriented. However, in the apo structure this arrangement is disrupted as G104 is extruded, leaving only G101–A102–A104–A106 for π–π stacking (Fig. 4e). In the adopted conformation, G104 engages with the Hoogsteen edge of A106 (G104*A106). Further, in the conformation found in the apo structure, A102 is present in the syn-conformation rather than in the anti-conformation found in the holo structure. The direct π–π stacking of A48 and A87 combined with the local rearrangement of the J6/1 junction effectively occludes the FMN-binding pocket, which is accompanied by an approximate reduction of binding pocket volume from 436 Å^3^ (holo) to 287 Å^3^ (apo) (Fig. 4h). Interestingly, the sequence of the J6/1 junction is highly conserved among FMN riboswitches (> 97% sequence conservation, R = purine, Fig. S 1) suggesting a functional relevance for the observed structural rearrangement in the apo structure.

### The binding site of the PC02 apo structure is stable during MD simulations

MD simulations were performed on ligand-bound and ligand-free PC02 holo and apo structures to investigate their overall stability and dynamics and that of the J6/1 junction over time. The following were used as starting structures: 1) the FMN-bound complex, 2) the experimentally determined apo structure, and 3) the conformation of the FMN-bound complex but with FMN removed. Three replicates were run of all simulations and simulation times ranged from 200 ns (FMN-bound complex) over 500 ns (apo structure) to 1 μs (FMN-bound conformation with FMN removed). In all three structures, the overall fold was mostly stable with an average backbone RMSD of 3.13 ± 0.344 Å for the FMN-bound complex, 3.51 ± 0.32 Å for the apo structure and 4.77 ± 0.54 Å for the structure with FMN removed (Fig. S 9).

In all simulations, the P1 and P4 stems were the most flexible part of the structures (Fig. 5). The J6/1 junction behaved differently in the simulations with the different starting structures. When starting with the FMN-bound complex, neither the binding site residues nor the J6/1 junction showed noticeable movements, and FMN stayed fixed in the binding pocket. Using the apo structure, the face-to-face stacking interactions between A48 and A87 remained stable throughout the simulations, while some flexibility was observed within the J6/1 junction: G104 that forms a Hoogsteen base pair with A106 in the crystal structure (**Fig.** 4e) moved down to pair with A105 instead in one of the three replicates and stayed in this conformation until the end of the simulation. In addition, the exposed U103 was very flexible and explored different conformations in each of the three replicates. Finally, when starting with the structure with FMN removed, A48 and A87 did not move to form π–π stacking with each other as seen in the apo structure. Instead, A48 rotated to form face-to-face stacking interactions to G49, similar to what was observed for the previous apo structure (PDB ID 2YIF, Fig. 1f). The J6/1 junction did not show increased flexibility when removing FMN, and it remained very stable throughout the simulations.

**Fig. 5.**
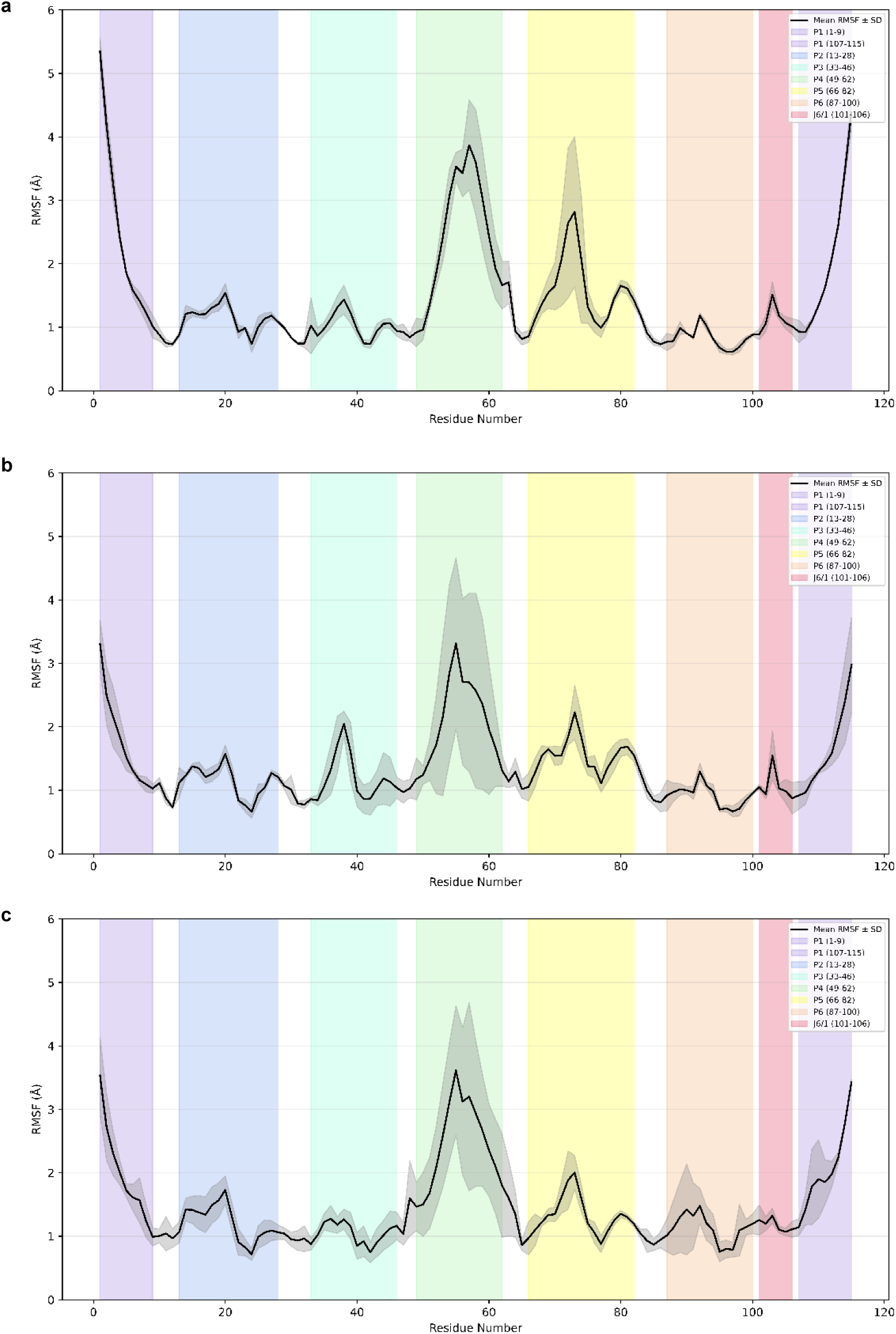
RMSF plots showing the movements of the residues in the FMN riboswitch (PC02) over time in the MD simulations. The solid black lines show the mean RMSF and the grey bands the standard deviations for each residue. Differently coloured bands highlight the different P-stem regions and the J6/1 junction. **a**) simulation the FMN-bound complex, **b**) simulation of the apo structure, and **c**) simulation of the FMN-bound complex but with FMN removed.

### Performance of RNAfold vs. newer 2D structure prediction tools

In our pipeline for construct design, we relied on the well-established but relatively old method RNAfold for 2D-structure prediction and stability assessment (Fig. 2a).^32^ While this has worked out in our hands, a clear limitation of RNAfold is that it cannot predict pseudoknots.^53^ To evaluate whether newer prediction tools agree with the thermodynamic evaluation of RNAfold of our crystallised constructs OS02, OS03 and PC02 as well as the *Fn* structure, we conducted a retrospective comparative analysis across eight pseudoknot-aware methods selected from the benchmark of Zhang *et al.* selected based on previous performance and storage requirements.^53^

Overall base-pairing accuracy was assessed by F1-score, the harmonic mean of sensitivity and positive predictive value, which balances recovery of reference base pairs against incorrectly predicted pairs.^68^ F1-scores were broadly comparable across all tools (Fig. 6a), ranging from 0.61 to 0.95 across all methods and constructs, with the majority falling between 0.75 and 0.90. KnotFold^63^ consistently outperformed all other methods, achieving the highest F1-score for every construct. Notably, RNAfold remained competitive for canonical base-pair prediction, despite lacking pseudoknot support. PC02 proved the most challenging construct for all tools obtaining the lowest average F1-score.

**Fig. 6.**
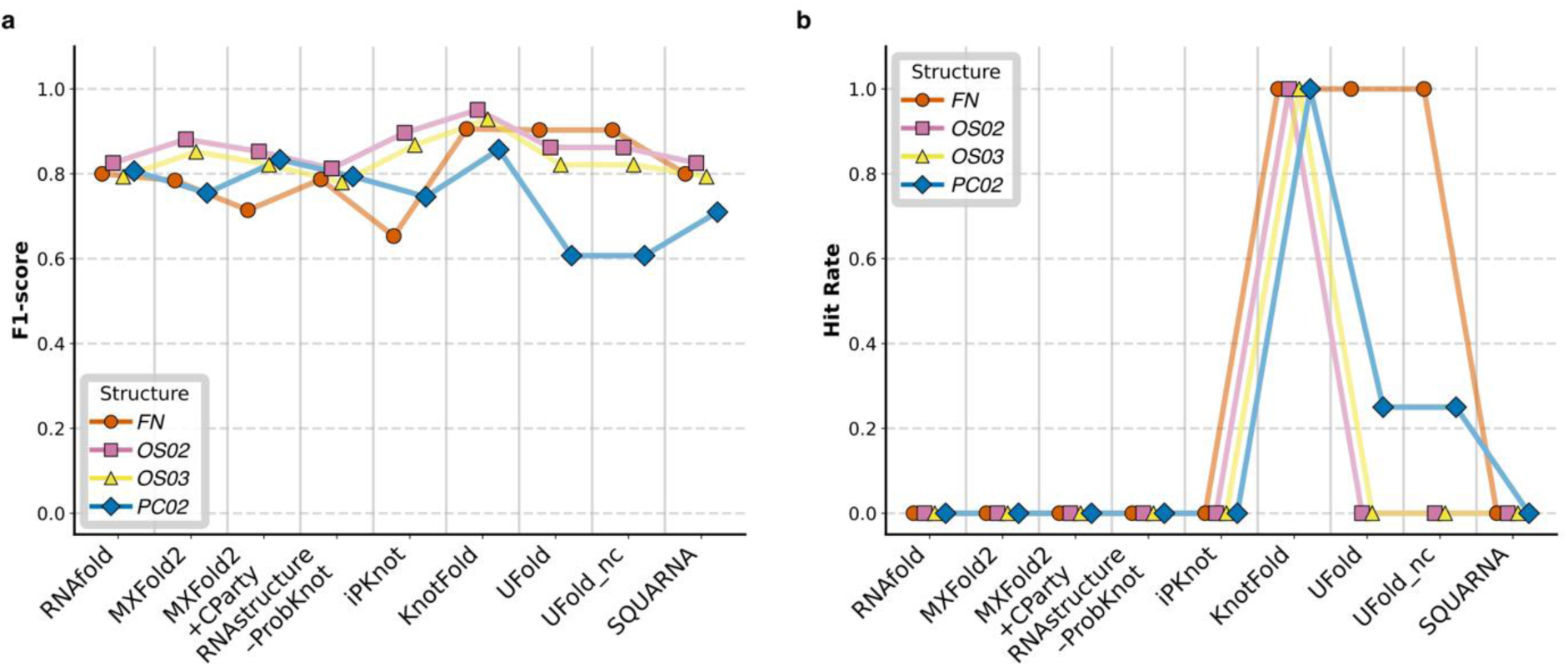
F1-score and pseudoknot recovery across 2D prediction tools. **a, b**) F1 scores (**a**) and pseudoknot hit rate (**b**) of crystallised FMN riboswitch constructs obtained with different 2D prediction methods. Alt text: Performance of ten RNA secondary-structure prediction tools evaluated against experimentally determined FMN riboswitch structures. In panel **a** the overall fold prediction accuracy is compared using F1 scores, while in panel **b** pseudoknot detection is assessed, showing that several methods accurately predict base-pairing patterns but differ substantially in their ability to recover native pseudoknot interactions.

Pseudoknot recovery was evaluated as the fraction of correctly identified pseudoknot base pairs among the four conserved P2–L6 and P5–L3 interactions (Fig. 6b). KnotFold was the only tool capable of recovering all four pseudoknot base pairs across all four constructs. The AI-based method UFold^62^ achieved a perfect recovery rate for *Fn* but failed entirely for the OS02 and OS03 sequences. In addition, for the PC02 sequence, it recovered only one out of four base pairs. All remaining tools failed to correctly predict any of the 4 pseudoknot base pairings across all constructs, despite being explicitly designed to handle this structural element.

Pseudoknot-aware fold stability was assessed by calculating adjusted minimum free energy (AMFE) values using efn2 following removal of non-supported non-canonical base pairs (Table S 5).^59,69,70^ A consistent construct stability ranking was observed across all prediction methods: The OS02 and OS03 constructs displayed the most favourable AMFE values, followed by PC02, with the one-piece *Fn* construct (PDB ID 3F2Q) ranked as the least stable one in every case. This ranking was fully reproduced by the original RNAfold predictions, confirming that the canonical base-pair accuracy of RNAfold was sufficient to preserve the relative stability ordering and that the thermodynamic optimisation strategy reliably identifies more stable constructs regardless of the accuracy of the prediction tool employed.

### Assessment of RNA 3D structure prediction tools for the prediction of FMN aptamer structures

In recent years efforts to predict the 3D structure of RNA have increased.^84^ However, compared to protein structures, the database for RNA structures is relatively small making method development but also the performance assessment more difficult. In particular, there are very few RNA structures of homologs in the public domain. Thus, the three new structures determined here offer a unique opportunity to assess how well different 3D structure prediction methods can handle sequence variations in structure prediction. To this end, we used the AI-based methods AF3, Boltz-2, and ESMfold2 to predict the structures of OS03 (ligand-bound) and PC02 (ligand-bound and ligand-free).^42,72,73^

Using AF3, the OS03–FMN prediction agreed overall well with the crystal structure (Fig. 7a, RMSD = 1.62 Å over 115 residues, TM-score 0.76). The largest derivation was found for the P4 and its capping loop and the 5′ end of P1 (Fig. 7a). These are the parts of the structure that are also most different to the *Fn* structure that was available when training AF3 (Fig. 3a). On the atom level, the main difference concerned the P2-stabilising base triple. In the OS03 crystal structure, C13 is extruded and interacts with the pseudoknot base pair forming the base triple C13•A29–U98 which is absent in the *Fn* structure (Fig. 3f). AF3 correctly reproduced the neighbouring G14–C28 Watson–Crick base pair but mispositioned the extruded C13 (Fig. 7d). Instead, it placed C13 in a similar orientation as observed in the *Fn* crystal structures, where C13 interacts with G14 rather than A29 (Fig. 1e). This arrangement brings the cytosine base of C13 in the AF3 model into close proximity (1.7 Å) to the ribose backbone of U98 as well as the U23 base, resulting in a steric clash between these residues (Fig. 7d). Similarly, A65 was placed too close to the FMN ligand (Fig. 7f).

**Fig. 7.**
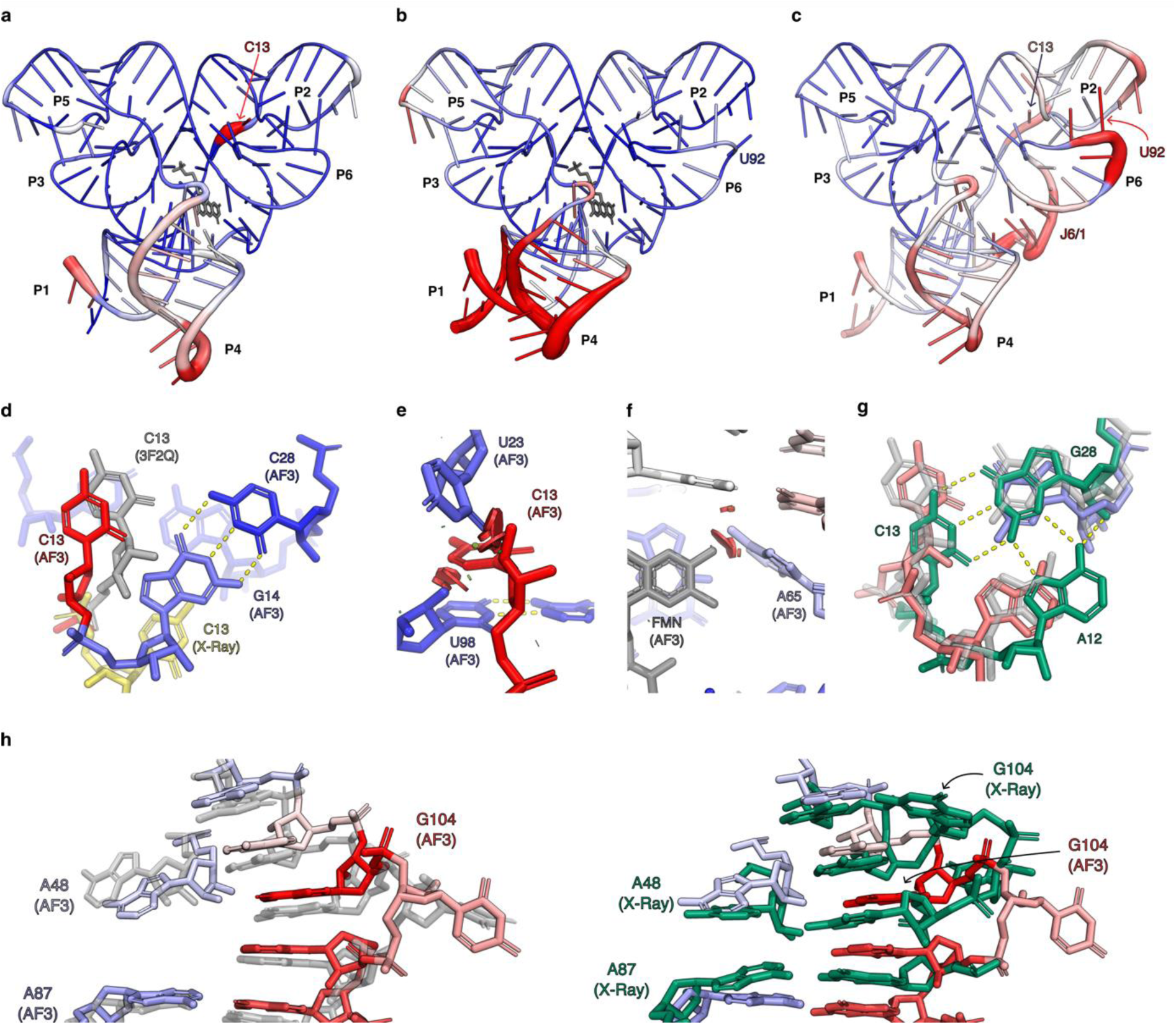
AF3 predictions of OS03-FMN, PC02-FMN and PC02 apo. **a**–**c**) AF3 models for OS03**-**FMN (**a**), PC02**-**FMN (**b**) and PC02 apo (monomer A, **c**) with the C1’ atom distance calculated against the respective crystal structures. Colour scheme spectrum blue-white-red (C1’ distance 0–5 Å) for all AF3 models shown in this figure. **d**) The base-triple C13•G28•A14 of the OS03**-**FMN AF3 model superimposed with the C13 position in structures of the *Fn*-FMN (grey, PDB ID 3F2Q) and OS03-FMN complexes (yellow). **e**,**f**) Severe van der Waals clashes (red discs) in the OS03**-**FMN AF3 model between C13 and surrounding bases (**e**) as well as FMN and surrounding bases (**f**) in AF3 model. **g**) Superposition of the C13•G28•A12 base-triple of the AF3 PC03 apo model with the structures of the *Fn*-FMN complex (grey) and the PC02 apo structure (monomer A, green). **h**) Superimposed binding pocket residues of the AF3 PC03 apo model with the *Fn* (PDB ID 2YIF, left) and PC02 (monomer A, green, right) apo structures. Alt text: Comparison of AF3 models of FMN-bound and apo riboswitch constructs show good agreement with crystal structures at the global fold level but diverge in functionally important local regions. Structural comparisons highlight incorrect modelling of base-triple interactions, incorrect prediction of the closed apo binding-pocket, and severe van der Waals clashes that imply AF3 reliance on memorisation rather than understanding underlying physics.

The PC02-FMN prediction obtained with AF3 showed a higher RMSD (2.44 Å over 115 residues, TM-score 0.76), which is largely attributable to an even poorer agreement in the P1 and P4 stems (Fig. 7b). In addition, like for OS03-FMN, the base triple involving C13 (C13•G28–A14) was predicted to closely resemble that of *Fn* rather than the experimentally determined arrangement (Fig. 7e).

The AF3 PC02–apo prediction showed the largest overall deviation (Fig. 7c, RMSD = 2.57 Å and 2.61 Å relative to monomers A and B of the crystal structure, respectively). In addition to mismatches between the P1 and P4 stems, AF3 failed to reproduce the closed binding-site conformation observed in our apo structure (Fig. 7h). The J6–1 junction was particularly affected, as the observed structural rearrangement in the apo crystal structure was not captured by the prediction. Further, the PC02 construct carries the additional nucleotide U92 extending the P6 loop (Fig. S 3). In the crystal structure this residue is solvent exposed and makes no significant interactions. This was correctly modelled in the PC02-FMN complex (Fig. 7b). In contrast, in the PC02 apo model, AF3 inserted U92 into the P6 stem in the apo prediction producing a marked mismatch with the experimental structure (Fig. 7c).

The 3D prediction models Boltz-2 and ESMfold2 showed a similar performance as AF3. The overall fold was correctly predicted, but there were deviations in the P4 stems in all models except the ESMfold2 prediction for OS03-FMN and in some predictions also for the P1 stem (Fig. S 10). Between 9-36 van der Waals clashes were found in the predicted models with Boltz-2 generating most per model (Table S 6). At the atomic level, for the Boltz-2 models among others prediction errors were found at the same positions as for the AF3 models as describe above, namely C13 (for OS03) and U92 in PC02 (FMN-bound and apo) (Fig. S 10). Notably, ESMfold2 placed U92 correctly, but also failed for C13.

## Discussion

RNA is notoriously difficult to crystallise, and there is no general approach for improving crystallisation outcomes. As a result, the number and diversity of RNA crystal structures remains limited, even though high-resolution structures are essential for the growing fields of RNA-targeted drug discovery and RNA biotechnology. To address this, we implemented a homologue-guided construct design pipeline that combines RNA secondary structure prediction with evolutionarily informed optimisation. This led to two constructs of the FMN riboswitch from two different organisms which allowed us to determine crystal structures in complex with FMN at resolutions of 2.44 and 2.49 Å. Furthermore, we were able to determine a new apo structure of the FMN riboswitch at a resolution of 2.34 Å. Together with MD simulations, this allows us to suggest a refined regularity mechanism of the FMN riboswitch. In addition, in the surge of AI and an increased interest in 2D and 3D structural prediction methods, we utilised our newly crystallised RNA sequences to investigate how some of these methods predict structures that were not part of their training set. We revealed that memorisation of training data was a reoccurring issue rather than true generalisation to unseen sequences. We expand on all these points below.

We have put together a pipeline to prioritize RNA sequences for crystallisation (Fig. 2). This pipeline relies on thermodynamic optimisation based on secondary structure prediction and yielded two champion sequences from *Oscillibacter sp*. and *Papillibacter cinnamivorans*. These sequences underwent subsequent rational structure optimisation resulting in four crystallising constructs, two for each sequence, leading to three new FMN bound structures with resolutions better than 2.5 Å compared to around 3.0 Å for previously determined structures.^16,20^ Importantly, all utilised constructs were one-piece constructs thus simplifying RNA production, crystallisation and structure determination of FMN riboswitch complexes.

Thermodynamic optimisation is an established strategy in RNA crystallisation, for example by utilising constructs from thermophilic bacteria.^85^ However, to our knowledge, a comprehensive homologue-guided construct optimisation approach like the one described here, in which all available sequences are computational characterised and triaged has not been described before. Notably, both selected linages from our pipeline are from non-thermophilic bacteria. The high success rate suggests that our strategy might be generalisable to guide RNA construct optimisation for other RNA families as well. We recommend that construct selection, and optimisation should not be restricted to sequences stemming from thermophiles but instead focus on the candidates with predicted high MFE frequency and low ensemble diversity among all available sequences. This approach will become even more powerful with the continuous growth of Rfam.^31^ However, construct PC02 does not pass the initially set cut-offs. The introduced point mutations to recreate the P2 base triple found in the *Fn* construct decreased the predicted MFE frequency and increased the ensemble diversity outside the chosen cut-offs and might have compromised resolution. That still good crystals with this construct were obtained hints that the limits were set too restrictive. Finding the optimal cut-offs will require more experiments with different constructs.

The improved resolution of the FMN riboswitch complexes determined herein revealed previously hidden details of FMN binding. Most notably, we observed for the first time a highly structured hydration network surrounding the FMN ligand (Fig. 3c). Detailed knowledge about these water-mediated contacts is important to be able to understand how FMN is recognised on the molecular level and to underpin structure-based design of new FMN riboswitch ligands.^86^ Furthermore, our structures diverge in the identity of the centrally coordinated metal ion anchoring FMN in the binding site (Fig. 3d). Previously, in this position a Mg^2+^ ion was found.^16,20^ While the observed Co^2+^ in OS02 and PC02 is plausible due to chemical similarity with Mg^2+^ the coordination of a monovalent K^+^ in OS03 was surprising. Firstly, the monovalent potassium ion is not fully capable in neutralising the two negative charges of the phosphate group of FMN. Secondly, this finding stands in contrast to previous titration studies which identified only divalent ions to bind into the phosphate binding pocket.^16^ Thirdly, OS03 has >99% sequence identity to OS02 (Fig. S 3, Fig. S 4) but still harbours a very different ion in the phosphate binding pocket, even so the K^+^ concentration in the crystallisation buffer was lower than for OS02. Collectively, our results provide structural evidence that divalent ions may not be mandatory for FMN recognition.

Furthermore, we obtained the first apo structure of an FMN riboswitch in which the FMN binding site does not resemble the ligand-bound conformation (Fig. 4). In contrast, for the previous apo structures no significant change in the binding pocket compared to the FMN bound state was observed (Fig. 4e,f).^20,21^ Instead, a slight movement of the P4 stem was noticed. Based on this Wilt *et al*. speculated that upon FMN binding the P4 stem modulates P1 stem stability and thereby gene regulation.^21^ Indeed, in the PC02 apo structure determined here the P4 stem adopts a different conformation than in the holo structure (Fig. 4d). However, even for our FMN-complexes the P1 and P4 stem conformations were variable, also when the sequences were > 99% similar as for the OS02 and OS03 construct (Fig. 3a, Fig. S 3, Fig. S 4). Furthermore, the MD simulations show a high flexibility for the P1 and P4 stems, independent of the starting structure (Fig. 5). Together with the fact that the P4 stem is only weakly conserved in length and sequence, this makes it less likely that the observed conformational flexibility of the P4 stem in the previous apo structure has a functional relevance.^21^ Rather, this reinforces that crystal structures only present static snapshots of flexible entries and therefore one has to be careful not to overinterpret slight movements of non-conserved, peripheral elements.

The here determined apo structure displays an occluded binding site conformation that does not allow binding of FMN. This observed rearrangement between apo and holo structure is locally confined and does not propagate to a global rearrangement (Fig. 4). This is consistent with previous SAXS studies which showed no significant change in the hydrodynamic radius between the ligand-bound and ligand-free FMN riboswitch.^26^ Furthermore, the local rearrangement is mostly restricted to the highly conserved J6/1 junction (sequence conservation >97 %, Fig. S 1, Fig. 4g). This high conservation suggests that J6/1 is essential for riboswitch function. Indeed, earlier structural probing studies of both the *Fn* and *B. subtilis* FMN riboswitch using SHAPE-MaP or nuclease digestion in the presence or absence of FMN have shown that the exposure of J6/1 is ligand-dependent. This has been puzzling because only one residue of this junction, namely A99/A102 (*Fn*/PC02 numbering), directly participates in FMN binding (Fig. 1f, Fig. 4g).^16,20,27^ The here revealed structural transition between the apo and holo structure delivers a convincing explanation for this observation, supporting that the apo state is functionally relevant. This is underlined by the MD simulations in which the overall conformation of the J6/1 junction was stable using all starting structures (Fig. 5). Likewise, also the direct A48–A87 π–π contacts in the closed apo structure were preserved along the trajectories. Therefore, both the apo and holo conformation appear to occupy a distinct, kinetically stable free-energy basin rather than one being a strained intermediate on the way to the other. In reality, the two states probably interconvert on a longer timescale, in agreement with the conformational selection model previously established for the FMN riboswitch.^20,87^ Our apo structure suggests that the J6/1 junction is mechanistically essential for this process through its role in transitioning between open and closed binding-site states. Because J6/1 lies directly upstream to the 3′ end of the P1 stem (Fig. S 1), its rearrangement may directly influence P1 stability and thus gene regulation through a ligand-depending formation of the transcription terminator in presence of FMN.^27^

Our homologue-guided optimisation pipeline relied on RNAfold, a well-established tool, albeit lacking the capability to predict pseudoknots.^32^ As pseudoknots are important structural elements of the FMN riboswitch (Fig. 1a) we carried out a retrospective evaluation of pseudoknot-aware 2D structure perdition tools. Of all pseudoknot-aware methods tested, only KnotFold consistently recovered the conserved pseudoknot interactions across all four constructs, whereas the other tools failed entirely (Fig. 6b). The predictions of the AI-based method UFold were only correct for the *Fn* construct, which is present in its training data, strongly implying memorisation rather than genuine generalisation to unseen variants. Nonetheless, using the wrongly predicted secondary structures as input for AMFE calculations, all of our constructs showed lower AMFE scores than the *Fn* construct, and this ranking held across all tested tools (Table S 5). This consistency suggests that the tools collectively captured the key structural elements governing thermodynamic stability, and that systematic limitations such as missed pseudoknots affected all constructs equally and therefore cancelled out in relative comparisons.

Finally, the newly determined structures are valuable test cases for 3D structure prediction tools. The number of experimentally determined RNA structures is small making the development of predictions methods for RNA more difficult than for proteins.^8,9^ In addition, for 51% of the Rfam families for which a structure is known (and 62% considering only the families with ≤ 20 PDB entries) only one construct has been used for structure determination (Fig. S 11). Consequently, small nuanced sequence variations resulting in silent structural changes are poorly characterised and poorly represented in the training and testing data. This is also the case for the here investigated FMN riboswitch which up to now has only been represented by the *Fn* construct. While the studied RNA 3D structure prediction tools were able to correctly predict the overall 3D structures of PC02 and OS03 bound to FMN, the predicted structures deviated from the experimental structures in regions with sequence variation, both on the backbone level and on the atom level (Fig. 7, Fig. S 10). In these areas, the predicted structures resembled more the *Fn* structure than the experimental structures. Surprisingly, the bias towards the previously known structure was sometimes so high, that the predicted structures even had van der Waals clashes (Fig. 7e, Table S 6). Such clashes have been observed before in predictions for large RNA structures (>5000 nucleotides) but we are not aware that the same has also been reported for shorter sequences.^88^ Unsurprisingly, all investigated 3D RNA prediction tools failed to reproduce the closed apo structure as all FMN riboswitch structures in the training set have an open binding site. Collectively, this underlines previous findings that deep-learning RNA 3D structure prediction tools, do not understand physics and predictions rely on memorisation rather than generalisation.^7,89^ Our newly obtained structures demonstrated that even slight sequence variations result in large local errors between prediction and crystal structure. Therefore, for reliable RNA structure prediction more diverse RNA structures are desperately needed, not only with respect to coverage of different RNA families but also with respect of different sequences within a family. Our construct design approach introduced here could help to fill this gap and to further populate RNA structure databases.

### Conclusions

The homologue-guided construct optimisation described here has the potential to offer a practical route to RNA constructs that crystallise reliably, diffract to higher resolution and to increase the observed structural details. Applied to the FMN riboswitch, this strategy not only improved crystallographic quality but also revealed conformational states not captured by the previously used construct. Benchmarking structure prediction tools with these new structures exposed a high degree of memorization and therefore poor performance to predict regions with sequence variation and limited structurally resolved conformational space. This highlights the need for not only a better coverage of RNA families but also a higher diversity within families to advance RNA structure prediction. We expect that systematic exploration of homologous constructs will broaden both the number and the diversity of experimentally determined RNA structures within an RNA family, extending our view of RNA conformational space and providing more representative data for training and benchmarking prediction tools. Ultimately, expanding the structural coverage of RNA in this way will deepen our understanding of RNA function and strengthen the foundation for structure-based targeting of RNA.

## Supplementary data

Supplementary data is available at NAR online.

## Acknowledgements

We wish to thank Khanh Kim Dao for the production of T7 RNA polymerase, Vladyslav Yadrykhinsky for practical help with crystallisation, Franziska Roßbach for help with IVT, and all members of the Brenk group for fruitful discussions and support.

During the preparation of this work, the authors used Claude (Anthropic), GitHub Copilot, and Microsoft Copilot for language editing and for assistance in developing analysis scripts (including B-factor analysis, pocket volume calculation, sequence diversity analysis, and clash analysis). All AI-generated text and code were reviewed and validated by the authors, who take full responsibility for the content of the final manuscript.

## Author contributions

J.H.: Construct design, crystallisation and structure determination and analysis. O.T.: MD simulations. G.D.: Retro perspective assessment of secondary structure prediction methods. A.M.A.: Clash analysis, RNA construct variation analysis. A.M.A., J.H.: RNA 3D structure prediction. K.B., J.H.: RNA production. P.K.: Phasing for the apo structure. R.B., B.E.H. and J.H conceived the study, and acquired funding. R.B., B.E.H., N.R., and V.P. provided supervision. J.H. and R.B. wrote the manuscript with input from all authors.

## Conflict of Interest

Gaia Dolcetti is pursuing an industrial PhD held by AstraZeneca AB R&D and University of Bergen in Norway. The authors report no other conflicts of interest in this work

## Funding

This project has received funding from the Research Council of Norway [335044], the European Union’s Horizon Europe research and innovation programme under the Marie Skłodowska-Curie grant agreement [10116866, TargetRNA], and the L. Meltzer Universitetsstiftelse [to J.H.]. We acknowledge the use of the Core Facility for Biophysics, Structural Biology, and Screening (BiSS) at the University of Bergen, which has received infrastructure funding from the Research Council of Norway through NORCRYST [245828] and NOR–OPENSCREEN [245922]. We acknowledge the following organizations for beamtime: the MAX IV Laboratory, DESY (Hamburg, Germany), a member of the Helmholtz Association HGF, and the European Synchrotron Radiation Facility (ESRF). At MAX IV, we used the BioMAX beamline under proposals 20240423 and 20250350. Research conducted at MAX IV, a Swedish national user facility, is supported by Vetenskapsrådet (Swedish Research Council, VR) under contract 2018-07152, Vinnova (Swedish Governmental Agency for Innovation Systems) under contract 2018-04969 and Formas under contract 2019-02496. Parts of this research at DESY were carried out at PETRA III and we would like to thank Taberman, H. and Hakanpaeae, J. for assistance in using beamline P11. Beamtime was allocated for proposal BAG20230676. Access to the synchrotron radiation facilities at ESRF was provided under proposal number MX-2501 and we would like to thank Davison, D., Cordara, G., Girodon, S., and Persico S. for assistance in using beamline MASSIF-1.^90^ We further acknowledge Sigma2, Norway for awarding this project access to the LUMI supercomputer, owned by the EuroHPC Joint Undertaking, hosted by CSC (Finland) and the LUMI consortium (project NN9376K).

## Data availability

The following has been deposited: :

• All retrieved FMN riboswitch sequences available in Rfam at the point study (DOI 10.5281/zenodo.23670562)

• A movie showing the transition between the apo and the ligand-bound structure (DOI 10.5281/zenodo.23670562)

• Visual representations of predicted and reference 2D structures for all four RNA constructs, together with the corresponding dot-bracket files and additional CT files generated by Ufold (DOI 10.5281/zenodo.23670562)

• The structures of the different FMN riboswitch sequences modelled with the investigated 3D predictions methods (DOI 10.5281/zenodo.23670562)

• The scripts used to run AF3 and to calculate the pocket volume, steric clashes and construct similarity within RNA families (DOI 10.5281/zenodo.23670562)

• The input and output files of the MD simulations (DOI 10.5281/zenodo.24373973).

• Diffraction raw data were deposited at proteindiffraction.org

• Atomic coordinates and structure factors were deposited in the PDB under accession numbers 50OJ (OS02–FMN), 50OS (OS03–FMN), 50RV (PC02–FMN), and 50OH (PC02 apo).

## Notes

https://zenodo.org/records/23670562

https://zenodo.org/records/24373973

### Competing Interest Statement

The authors have declared no competing interest.

