## Supplementary information for "Hunting the One Piece: Homologue-Guided Construct Optimisation reveals new structural Insights about the FMN Riboswitch Aptamer"

Electronic Supporting information

Table S 1. Energetic profiling of top ranked FMN riboswitch sequences compared to the crystallised *Fn* sequence (PDB ID 3F2Q). 22 sequences had an ensemble diversity < 4.5 and they are listed together with their Rfam accession codes. Constructs with MFE frequency > 0.5 and a predicted 2D structure resembling the one predicted for the reference sequence (blue) were pursued for optimization (green), while constructs without a matching 2D structure were rejected (red).

| Accession | Length | MFE [kcal/mol] | MFE frequency | MFE /length | Ensemble diversity | GC content [%] | 2D plot | Organism |
|---|---|---|---|---|---|---|---|---|
| 3F2Q (reference) | 112 | -31.81 | 0.17 | -0.28 | 14.88 | 46.4 | 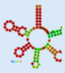 | *Fusobacterium nucleatum* |
| KK070001.1 | 130 | -63.50 | 0.26 | -0.49 | 2.60 | 66.9 | 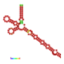 | *Brachybacterium phenoliresistens* |
| CAFE01000158.1 | 162 | -81.60 | 0.01 | -0.50 | 2.86 | 67.9 | 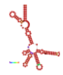 | *Candidatus Burkholderia* |
| FR879687.1 | 120 | -46.30 | 0.55 | -0.39 | 2.86 | 61.7 | 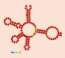 | *Clostridium* sp. |
| FWXW01000001.1 | 119 | -48.10 | 0.53 | -0.40 | 3.19 | 58.8 | 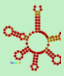 | *Papillibacter cinnamivorans* |
| KI391948.1 | 126 | -54.50 | 0.41 | -0.43 | 3.26 | 57.9 | 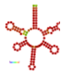 | *Ruminococcaceae bacterium* |
| CP017297.1 | 130 | -67.30 | 0.38 | -0.52 | 3.31 | 68.5 | 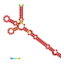 | *Brachybacterium* sp. |
| CP001643.1 | 130 | -68.80 | 0.34 | -0.53 | 3.49 | 68.5 | 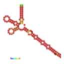 | *Brachybacterium faecium* |
| KI535334.1 | 127 | -51.70 | 0.43 | -0.41 | 3.59 | 58.3 | 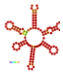 | *Firmicutes bacterium* |
| CP009223.1 | 118 | -36.60 | 0.27 | -0.31 | 3.79 | 47.5 | 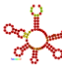 | *Weissella ceti* |
| GG770225.1 | 118 | -40.00 | 0.32 | -0.34 | 3.84 | 52.5 | 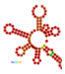 | *Scardovia inopinata* |
| AYYO01000010.1 | 118 | -43.50 | 0.25 | -0.37 | 3.87 | 56.8 | 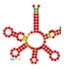 | *Lactobacillus sharpeae* |
| CP002582.1 | 123 | -41.10 | 0.28 | -0.33 | 4.02 | 48.8 | 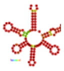 | *Clostridium lentocellum* |
| ADAD01000134.1 | 117 | -34.70 | 0.29 | -0.30 | 4.06 | 45.3 | 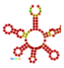 | *Leptotrichia goodfellowii* |

| | | | | | | | | |
|---|---|---|---|---|---|---|---|---|
| CP018906.1 | 121 | -40.80 | 0.29 | -0.34 | 4.15 | 52.9 | 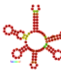 | *Lactobacillus curieae* |
| KI271733.1 | 114 | -43.90 | 0.60 | -0.39 | 4.20 | 57.0 | 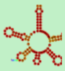 | *Oscillibacter* sp. |
| CP001823.1 | 132 | -59.90 | 0.20 | -0.45 | 4.21 | 67.4 | 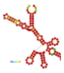 | *Sphaerobacter thermophilus* |
| CP002299.1 | 132 | -68.90 | 0.72 | -0.52 | 4.25 | 69.7 | 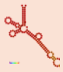 | *Frankia inefficax* |
| CP001685.1 | 138 | -39.10 | 0.20 | -0.28 | 4.30 | 38.4 | 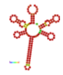 | *Leptotrichia buccalis* |
| FUZT01000010.1 | 119 | -46.10 | 0.25 | -0.39 | 4.33 | 51.3 | 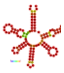 | *Clostridium halophilum* |
| CP001739.1 | 119 | -32.90 | 0.39 | -0.28 | 4.39 | 41.2 | 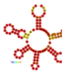 | *Sebaldella termitidis* |
| LSRN01000100.1 | 118 | -38.70 | 0.32 | -0.33 | 4.47 | 46.6 | 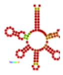 | *Alkalibacterium* sp. |
| LKET01000032.1 | 115 | -35.40 | 0.35 | -0.31 | 4.50 | 48.7 | 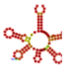 | *Oxobacter pfennigii* |

Table S 2. DNA sequences used in this study. Minimal T7RNAP promotor region (blue), hyperactive promotor (green), 5′ hammerhead (HH) ribozyme (red), recognition strand required for HH cleavage (pink, underlined) is complementary to the underlined region in black, sequence of interest (black). 2′-O-methylated nucleotides are indicated with a small “m”.

| Construct | DNA backbone | Organism | Rfam accession code |
| --- | --- | --- | --- |
| OS01 | | *Oscillibacter* sp. KLE 1745 | KI271733.1 |
| | Top strand | TAATACGACTCACTATAG | |
| | Bottom strand | mGmATCTTCTTTCATCCAGACTTTACTGTCGGCCTTGGAGTTTCACCAAGTCTG<br>CCTTTCGGCTCGCGGGCTGTACCGCCGGTGGGGAATTTCACCCCGCCCTGAAG<br>ATCTATAGTGAGTCGTATTA | |
| OS02 | Fw-primer | TAATACGACTCACTATAGATCTTCAGGG | |
| | Bw-primer | mGmATCTTCTTTCATCCAGACTTTACTGTCG | |
| | Cloned in pUC57 | TAATACGACTCACTATAGATCTTCAGGGCGGGGTGAAATTCCCCACCGGCGGT<br>ACAGCCCGCGAGCCCAGGAAACTGGGCAGACTTGGTGAAACTCCAAGGCCGA<br>CAGTAAAGTCTGGATGAAAGAAGATC | |
| OS03 | Top strand | TAATACGACTCACTATAGGGATAATCTGAAGATCCCTGATGAGTCCGTGAGGA<br>CGAAACGGTACCCGGTACCGTCGGATCTTCAGGGCGGGGTGAAATTCCCCACC<br>GGCGGTACAGCCCGCGAGCCCAGGAAACTGGGCAGACTTGGTGAAACTCCAA<br>GGCCGACAGTAAAGTCTGGATGAAAGAAGATC | |
| | Bottom strand | mGmATCTTCTTTCATCCAGACTTTACTGTCG | |
| PC01 | | Papillibacter cinnamivorans | FWXW01000001.1 |
| | Fw-primer | TAATACGACTCACTATAGGGATAATC | |
| | Bw-primer | mGmCATCTTCTTTCATCCAGACTGTA | |
| | Cloned in pUC57 | TAATACGACTCACTATAGGGATAATCTGAAGACACCTGATGAGTCCGTGAGGA<br>CGAAACGGTACCCGGTACCGTCGTGTCTTCAGGGCGGGGTGAAAGTCCCCACC<br>GGCGGTATAGTCCGCGAGCGGCCTCGGCCGCAGAACCGGTTGGATTCCGGTAC<br>CGACAGTTACAGTCTGGATGAAAGAAGATGC | |
| PC02 | Fw-primer | TAATACGACTCACTATAGGGATAATC | |
| | Bw-primer | mGmCATCTTCTTTCATCCAGACTGTA | |
| | Cloned in pUC57 | TAATACGACTCACTATAGGGATAATCCGAAGACACCTGATGAGTCCGTGAGGA<br>CGAAACGGTACCCGGTACCGTCGTGTCTTCGGGGCAGGGTGAAAGTCCCGACC<br>GGCGGTATAGTCCGCGAGCGGCGAAAGCTGCAGAACCGGTTGGATTCCGGTAC<br>CGACAGTTACAGTCTGGATGAAAGAAGATGC | |

Table S 3. RNA sequences and crystallisation conditions used in structural studies. For all constructs, RNA was buffer exchanged into the respective refolding buffer and refolded by heat denaturation at 95 °C, followed by 30 min incubation on ice. Prior to crystallization, RNA and FMN concentrations were adjusted to the indicated final values. RNA and mother liquor were plated in 2:1, 1:1 and 1:2 ratio with a final drop volume of 300 nL.

| Construct (PDB ID) | Refolding buffer | Concentration | Mother liquor | Cryo buffer | Res. [Å] | Space group | Crystal image |
|---|---|---|---|---|---|---|---|
| OS02 (50OD) | 100 mM KOAc, 4 mM $MgCl_2$, pH 6.8 | c(RNA) = 100 µM<br>c(FMN) = 1 mM | 50 mM MES pH 7.5, 0.2 M KCl, 5 mM $Co(NH_3)_6Cl_3$, 35% (v/v) MPD | direct | 2.66 | $P\ 4_3\ 2_1\ 2$ | 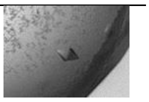 |
| | GAUCUUCAGGGCGGGGUGAAAUUCCCCACCGGCGGUACAGCCCGCGAGCCCAGGAAACUGGG<br>CAGACUUGGUGAAACUCCAAGGCCGACAGUAAAGUCUGGAUGAAAGAAGAUC | | | | | | |
| OS03 (50OS) | 100 mM KOAc, 4 mM $MgCl_2$, pH 6.8 | c(RNA) = 250 µM<br>c(FMN) = 750 µM | 0.1 M MIB pH 8.0, 55% (v/v) MPD | direct | 2.44 | $P\ 2_1\ 2_1\ 2$ | 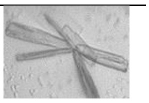 |
| | GGAUCUUCAGGGCGGGGUGAAAUUCCCCACCGGCGGUACAGCCCGCGAGCCCAGGAAACUGG<br>GCAGACUUGGUGAAACUCCAAGGCCGACAGUAAAGUCUGGAUGAAAGAAGAUC | | | | | | |
| PC02 (50RV) | 100 mM KCl, 5 mM $MgCl_2$, 5 mM HEPES, pH 7.54 | c(RNA) = 100 µM<br>c(FMN) = 1 mM | 20 mM $MgSO_4$, 2 mM $CoCl_2 \cdot 6\ H_2O$, 50 mM $(CH_3)_2AsO_2Na \cdot 3\ H_2O$ pH 6.0, 25% (v/v) MPD, 0.5 mM Spermine, pH 6.3 | direct | 2.49 | $P\ 4_3\ 2_1\ 2$ | 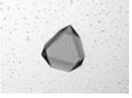 |
| | GUGUCUUCGGGGCAGGGUGAAAGUCCCGACCGGCGGUAUAGUCCGCGAGCGGCGAAAGCUGC<br>AGAACCGGUUGGAUUCCGGUACCGACAGUUACAGUCUGGAUGAAAGAAGAUGC | | | | | | |
| PC02 (50OH) | 100 mM KCl, 5 mM $MgCl_2$, 5 mM HEPES, pH 7.54 | c(RNA) = 100 µM<br>APO | 0.1 M SPG pH 8, 30% (w/v) PEG 1000 | 30% PEG 400 | 2.34 | $P\ 6_5\ 2\ 2$ | 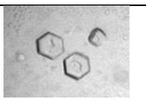 |
| | GUGUCUUCGGGGCAGGGUGAAAGUCCCGACCGGCGGUAUAGUCCGCGAGCGGCGAAAGCUGC<br>AGAACCGGUUGGAUUCCGGUACCGACAGUUACAGUCUGGAUGAAAGAAGAUGC | | | | | | |

Table S 4. Data-collection and refinement statistics. Values in parentheses are for the highest resolution shell.

| **Name** | **OS02** | **OS03** | **PC02 (holo)** | **PC02 (apo)** |
| --- | --- | --- | --- | --- |
| PDB code | 5OOJ | 5OOS | 5ORV | 5OOH |
| **Data collection** | | | | |
| Space group | $P\ 4_3\ 2_1\ 2$ | $P\ 2_1\ 2_1\ 2_1$ | $P\ 4_3\ 2_1\ 2$ | $P\ 6_5\ 2\ 2$ |
| Cell dimensions | | | | |
| a, b, c [Å] | 77.19, 77.19, 154.03 | 58.99, 77.45, 78.12 | 85.66, 85.66, 105.31 | 69.06, 69.06, 537.28 |
| α, β, γ [deg] | 90, 90, 90 | 90, 90, 90 | 90, 90, 90 | 90, 90, 120 |
| Wavelength [Å] | 1.03338 | 0.9650 | 0.7290 | 1.0332 |
| Resolution [Å] | 44.53 – 2.66<br>(2.82 – 2.66) | 77.45 – 2.44<br>(2.53 – 2.44) | 44.86 – 2.49<br>(2.59 – 2.49) | 67.16 – 2.34<br>(2.47 – 2.34) |
| Rpim | | 0.040 (0.515) | 0.023 (0.381) | 0.049 (0.839) |
| Rmeas | 0.104 (3.641) | 0.095 (0.840) | 0.114 (1.991) | 0.229 (4.004) |
| I / σI | 12.16 (0.48) | 11.6 (2.1) | 19.7 (2.3) | 12.7 (1.5) |
| Completeness (spherical) [%] | 99.93 (99.96) | 97.5 (86.4) | 100.0 (100.0) | 86.1 (29.3) |
| Completeness (ellipsoidal) [%] | -- | -- | -- | 93.9 (57.3) |
| Redundancy | 7.88 (8.07) | 4.9 (2.2) | 25.8 (26.9) | 38.1 (43.0) |
| CC1/2 | 0.999 (0.287) | 0.997 (0.755) | 0.998 (0.408) | 0.990 (0.398) |
| **Refinement** | | | | |
| Resolution [Å] | 44.53 – 2.66 | 55.00 – 2.44 | 27.15 – 2.49 | 59.81 – 2.34 |
| No. Reflections | 13992 (1496) | 13393 (2397) | 14258 (1552) | 29137 (1460) |
| Rwork / Rfree | 0.205 / 0.240 | 0.205 / 0.261 | 0.207 / 0.241 | 0.227 / 0.270 |
| No. atoms | 2566 | 2679 | 2593 | 5064 |
| RNA | 2452 | 2472 | 2474 | 4948 |
| Ions and Ligands | 97 | 43 | 51 | 15 |
| Solvent | 17 | 164 | 68 | 101 |
| Average B-factors [$Å^2$] | 90.55 | 49.80 | 74.40 | 56.10 |
| RNA | 90.68 | 50.44 | 74.71 | 56.24 |
| Ions and Ligands | 91.03 | 43.45 | 66.73 | 58.08 |
| Solvent | 69.04 | 41.71 | 68.90 | 48.73 |
| R.M.S deviations | | | | |
| Bond length [Å] | 0.007 | 0.005 | 0.005 | 0.006 |
| Bond angles [deg] | 1.25 | 1.05 | 1.10 | 1.19 |

Table S 5. Adjusted minimum free energy (AMFE) of predicted FMN riboswitch secondary structures. AMFE values (kcal/mol per 100 nt) for secondary structures predicted by nine tools across four FMN riboswitch sequences (*Fn* one-piece (from PDB ID 3F2Q), OS02, OS03 and PC02), calculated using efn2 from the RNAstructure package. Values calculated using the experimentally determined reference structures are included for comparison. Missing values (—) for UFold and UFold_nc arise from the predicted structures containing two-nucleotide loops, to which efn2 assigned a prohibitive energy penalty that is not physically meaningful.

| | *Fn* one-piece | OS02 | OS03 | PC02 |
| --- | --- | --- | --- | --- |
| | AMFE (kcal/mol per 100 nt) | | | |
| RNAfold | –25.9 | –40.1 | –39.7 | –35.0 |
| KnotFold | –3.4 | –19.5 | –19.3 | –7.4 |
| MXFold2 | –16.1 | –33.8 | –33.5 | –19.8 |
| MXFold2+Cparty | –14.7 | –31.9 | –31.7 | –31.6 |
| RNAstructure–ProbKnot | –17.8 | –34.0 | –33.7 | –32.0 |
| SQUARNA | –25.9 | –40.1 | –39.7 | –33.5 |
| UFold | — | –22.4 | –37.0 | — |
| UFold_nc | — | –22.4 | –37.0 | — |
| iPKnot | –11.1 | –30.9 | –30.6 | –17.6 |
| Crystallographic reference | –5.6 | –23.1 | –19.0 | –15.5 |

Table S 6. Number of severe clashes in the structures from each model based on MolProbity[1] clash cutoff of $\geq 0.9$ Å. The color scale runs from white (0) to dark red (59), with darker red indicating higher number of severe clashes.

| Construct | Model | Severe clashes involving heavy atoms only | Severe clashes involving heavy atoms and hydrogens |
| --- | --- | --- | --- |
| PC02 (apo) | Crystal | 0 | 0 |
| PC02 (with FMN) | Crystal | 0 | 0 |
| OS03 (with FMN) | Crystal | 0 | 0 |
| PC02 (apo) | AF3 | 12 | 7 |
| PC02 (with FMN) | AF3 | 10 | 6 |
| OS03 (with FMN) | AF3 | 10 | 9 |
| PC02 (apo) | Boltz2 | 59 | 23 |
| PC02 (with FMN) | Boltz2 | 52 | 13 |
| OS03 (with FMN) | Boltz2 | 44 | 18 |
| PC02 (apo) | ESM | 14 | 13 |
| PC02 (with FMN) | ESM | 13 | 4 |
| OS03 (with FMN) | ESM | 3 | 5 |

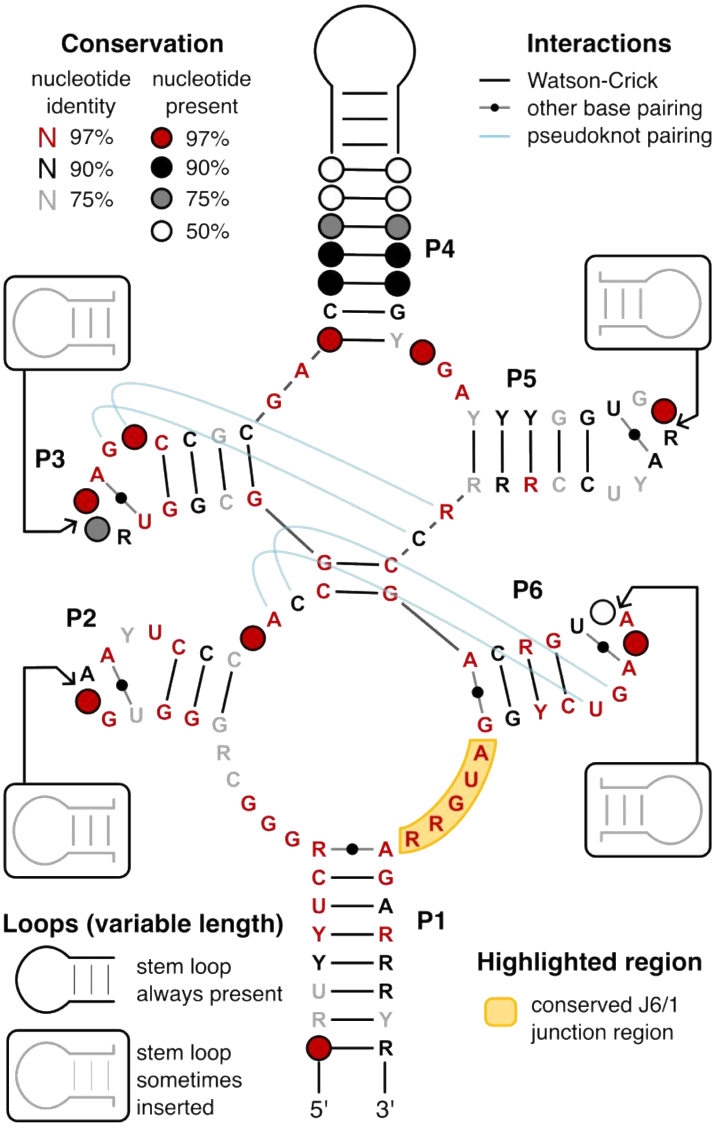



Fig. S 1. Consensus secondary structure of the FMN riboswitch based on riboswitch sequence alignments (adopted from Barrick and Breaker[2]). R = purine and Y = pyrimidine bases. Long-range pseudoknot pairings are indicated as cyan lines. The conserved J6/1 junction (yellow) is highlighted. The 2D sketch was created with RNAcanvas[3] and modified in Inkscape.

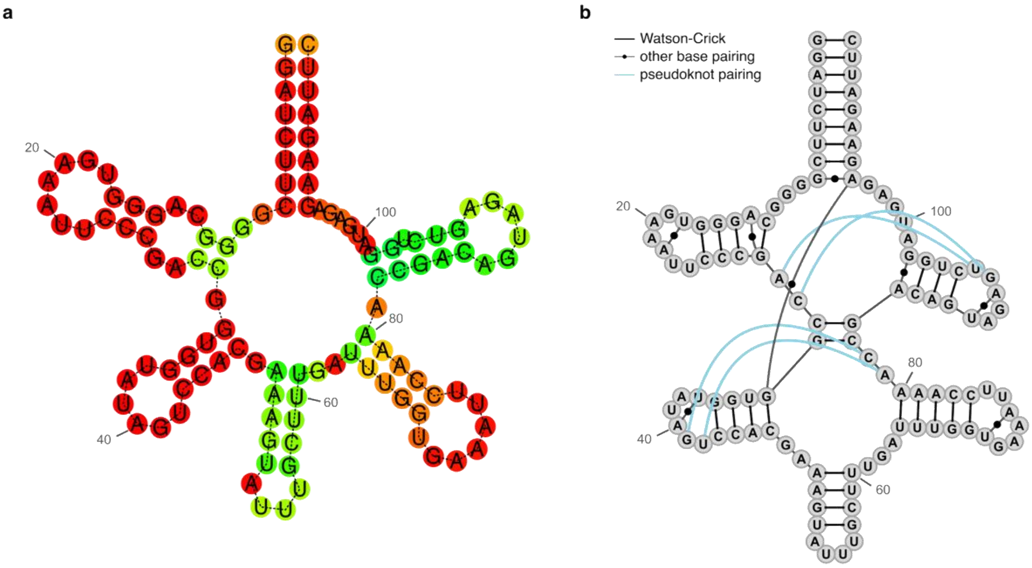


Fig. S 2. Secondary structure predicted with RNAfold versus experimentally determined secondary structure of the *Fn* FMN riboswitch. **a**) Secondary structure predicted by RNAfold.[4] **b**) Experimentally determined secondary structure of the riboswitch. 2D MFE plot (left) was generated with the RNAfold webserver, the 2D plot of actual secondary structure (right) was generated with RNAcanvas**Error! Bookmark not defined.** and modified in Inkscape.

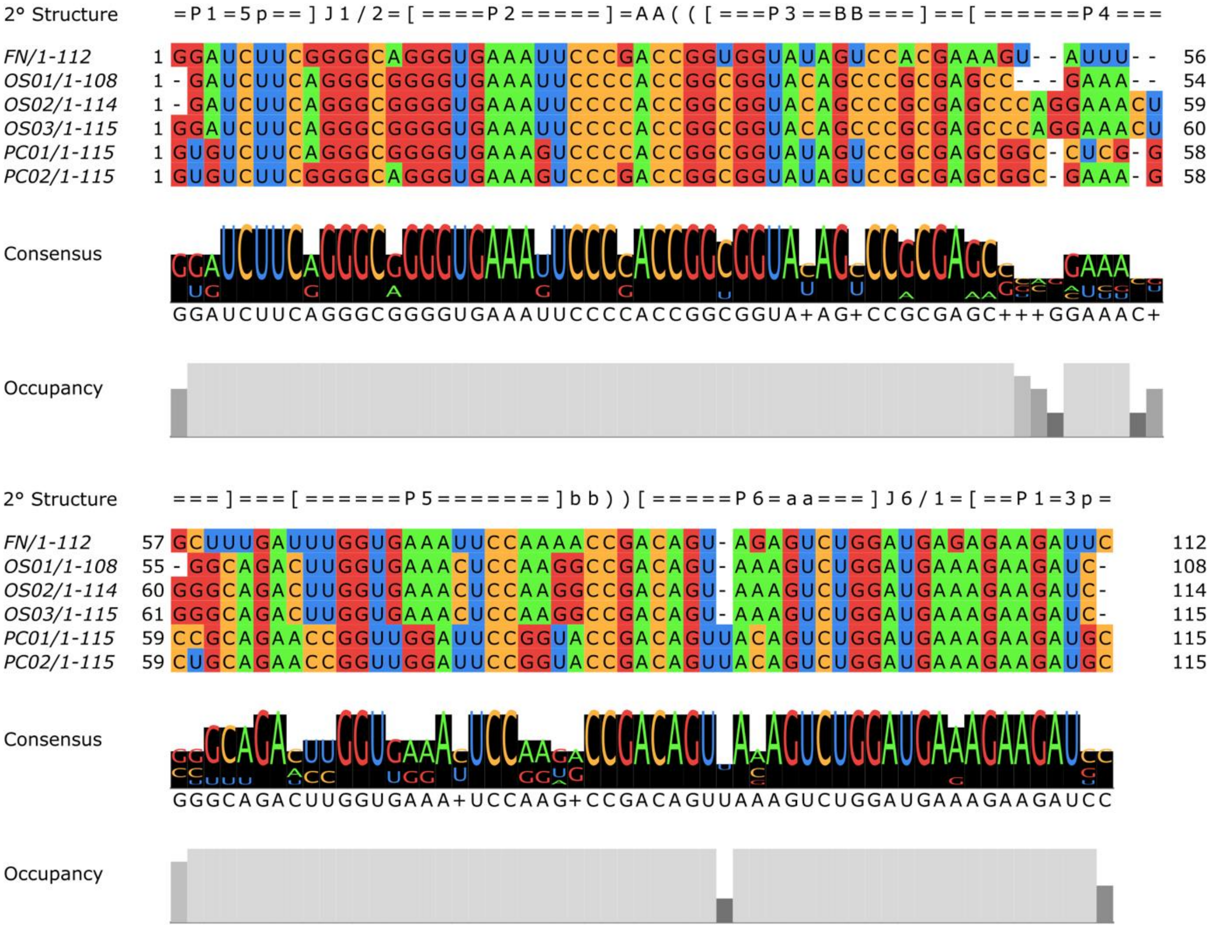


Fig. S 3. Sequence alignment of key sequences used for construct optimization. Sequence alignment was performed via Clustal Omega[5] and the P4 stem residues were manually adjusted in Jalview.[6] Colour scheme: A (green), C (orange), G (red), and U (blue). Secondary structure elements indicating the stems P1–P6, junction regions J, the two pseudoknots AAaa and BBbb as well as the central 2 bp helix (( )) were added in Inkscape.

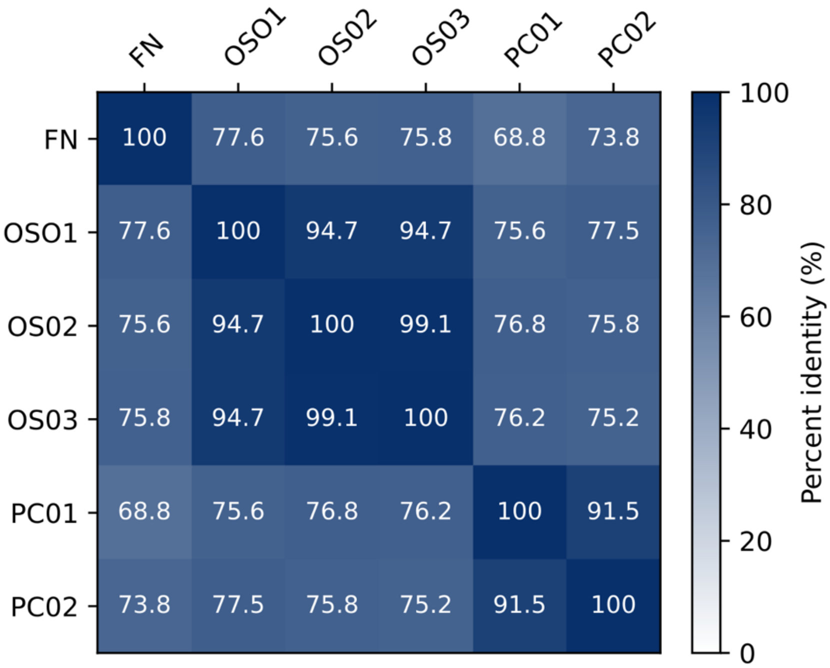


Fig. S 4. Percent identity matrix based on pairwise sequence alignments between all five constructs used for crystallisation and the reference sequence from the *Fn* FMN riboswitch (FN).

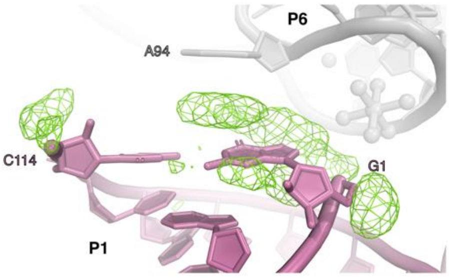


Fig. S 5. Unmodelled electron density in construct OS02. Unmodelled density at the end of P1 stem could fit another nucleobase to facilitate crystal contact between P1 and A94 of a neighbouring asymmetric unit (grey).

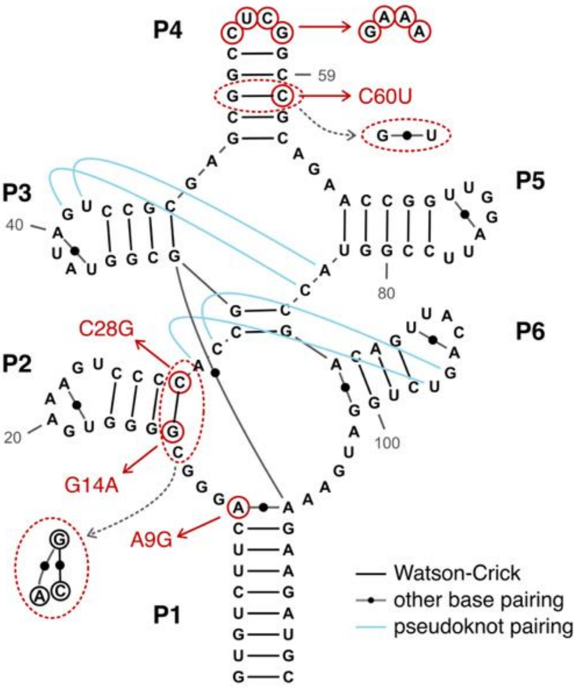


Fig. S 6. Mutations introduced to rigidify PC01, yielding construct PC02. The P4-capping tetraloop was exchanged to GAAA; C60U introduced a GU wobble position to vary local helical twist and stacking interactions. G14A and C28G were anticipated to replicate a base triplet and A9G to recapitulate a base tetrad found in the *Fn* FMN riboswitch structure. The 2D plot was generated with RNAcanvas[3] and modified in Inkscape.

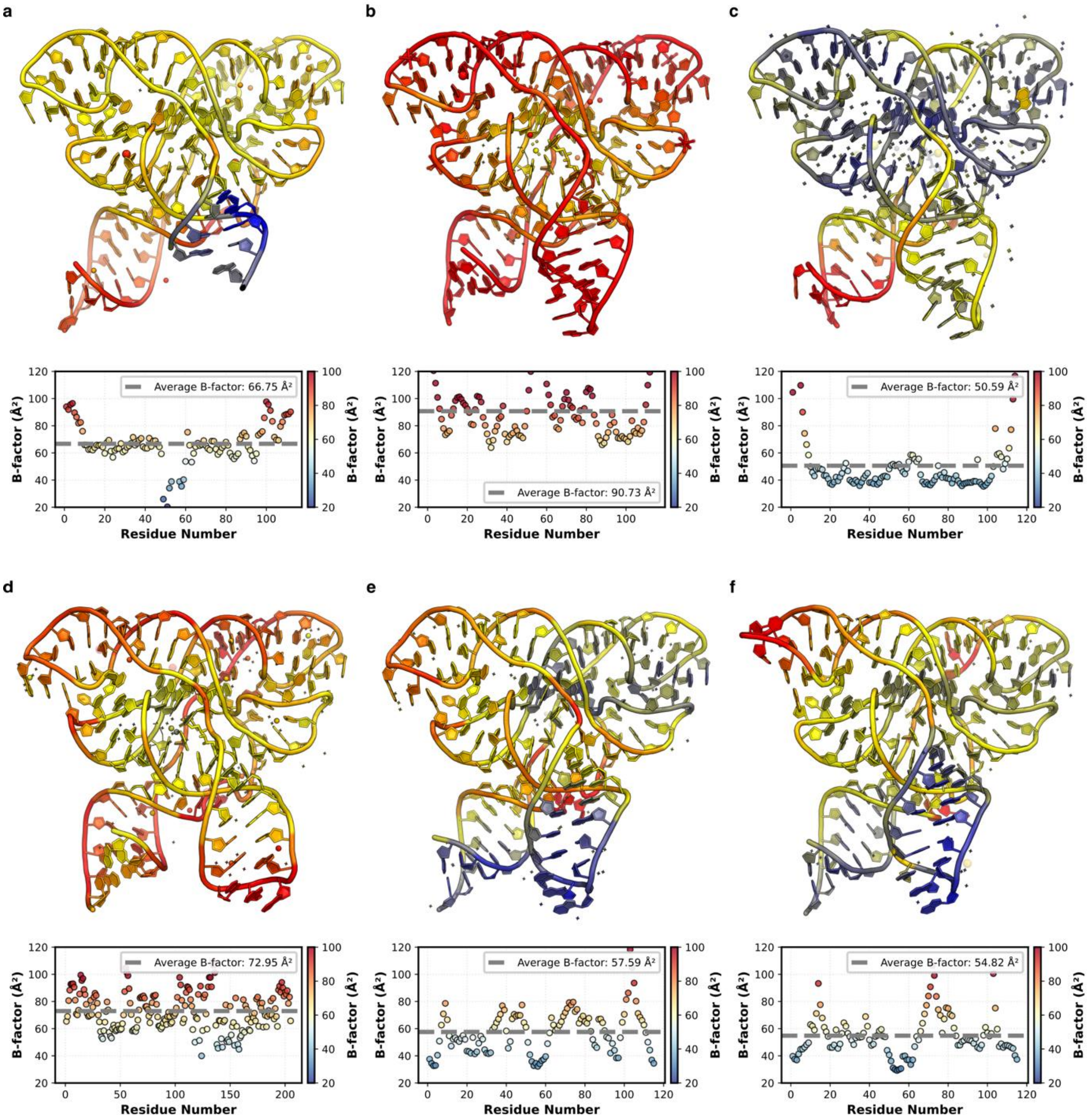


Fig. S 7. B-factor distribution in the crystal structures obtained with the different constructs. **a–f)**, Structures colour coded by B-factors of all atoms (top) together with the distribution of the average per-residue B-factors (bottom): *Fn* reference structure (PDB ID 3F2Q, (**a**), OS02 (**b**), OS03 (**c**), and PC02 (**d**) in complex with FMN, and both PC02 apo monomers A (**e**) and B (**f**).

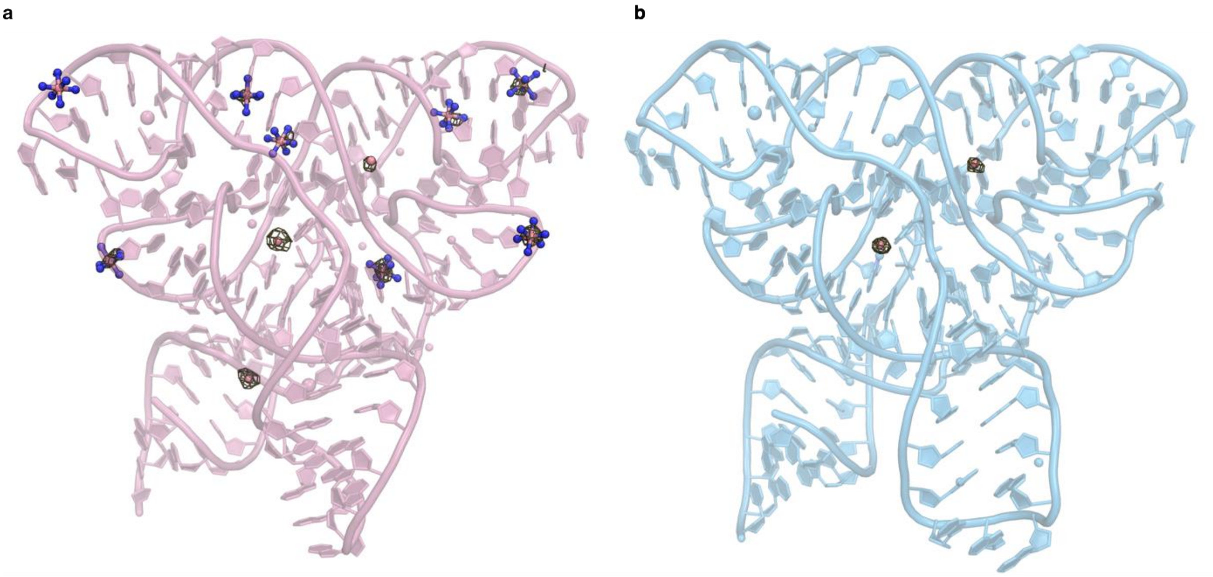


Fig. S 8. Heavy atom positions determined via anomalous diffraction. Anomalous difference Fourier maps (contoured at $5\sigma$ in orange) were used to identified cobalt hexamine and cobalt positions (highlighted) in OS02-FMN (**a**) and PC02-FMN (**b**).

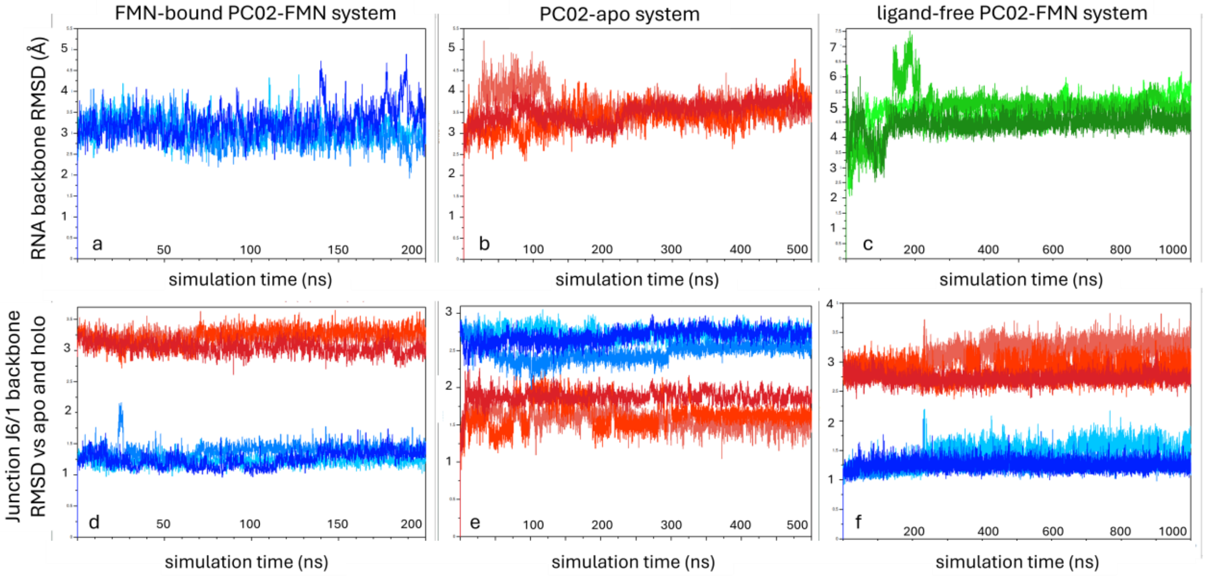


Fig. S 9. RNA backbone RMSDs over the course of the simulations. **a**–**c)** Full-RNA backbone RMSD for the simulations of the PC02-FMN system with FMN bound (**a**), the PC02-apo system (**b**), the ligand-free PC02-FMN system (**c**). **d**–**f)** Backbone RMSD for the junction P6/1 with respect to the PC02-FMN (blue) and PC02-apo (red) structures for the simulations of the PC02-FMN system with FMN bound (**d**), the PC02-apo system (**e**), and the ligand-free PC02-FMN system (**f**). Different shades of the same colours represent different replicates of the same simulation.

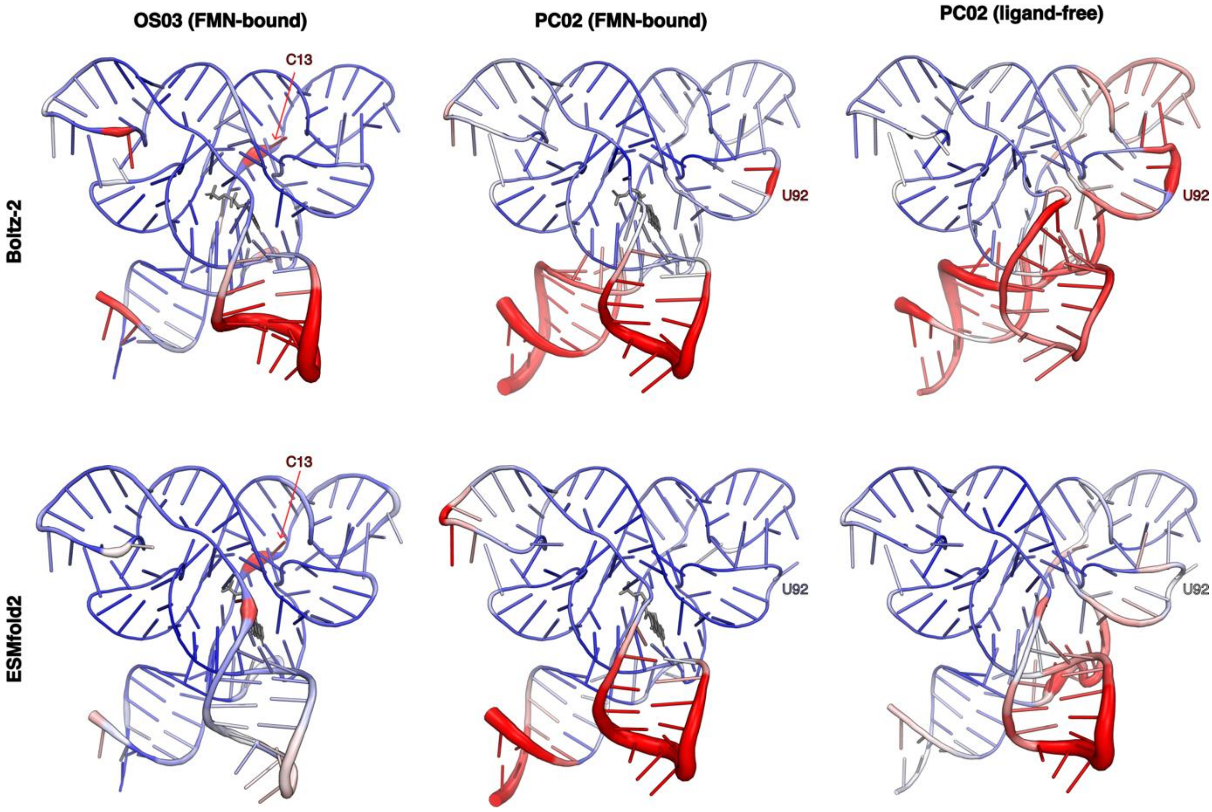


Fig. S 10. Boltz-2 and ESMfold2 predictions of OS03-FMN, PC02-FMN, and PC02 apo. Boltz-2 (top) and ESMfold2 (bottom) models for OS03-FMN (left), PC02-FMN (middle), and PC02 apo (monomer A, right) with the C1' atom distance calculated against the respective crystal structures. Colour scheme spectrum blue-white-red (C1' distance 0–5 Å).

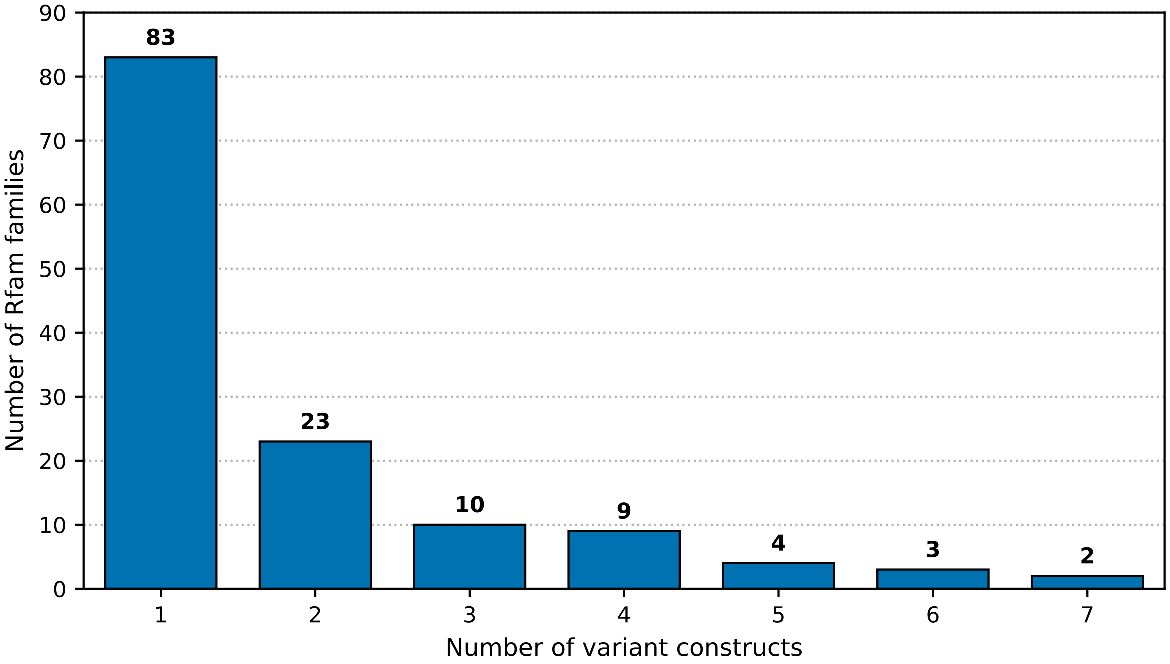


Fig. S 11. Construct variations among the deposited structures across RNA families in the Rfam database. Global (Needleman–Wunsch) alignment via Edlib[7] with a pairwise sequence identity threshold of 80% was applied, below which deposited structures were considered variant constructs. Percent identity was calculated as: exact matches / total aligned columns. Gaps are included as mismatching columns in the denominator. RNA families (total 162) with more than 20 deposited PDB structures (representing 28 RNA families) were excluded from the analysis due to computational complexity.
